# Mapping Stem Cell Extracellular Vesicle Recipients Reveals Age-Dependent Retargeting

**DOI:** 10.64898/2026.12.10.772984

**Authors:** Nicholas T. Thomas, Tolulope P. Saliu, Bonnie J. Walton, Jensen Goh, Julia G. Williams, Benjamin I. Burke, Jainil Daredia, Lauren A. Depa, Kevin A. Murach, Christopher S. Fry, Charlotte A. Peterson, John J. McCarthy, Ahmed Ismaeel, Yuan Wen

**Affiliations:** Department of Physiology, College of Medicine, University of Kentucky, Lexington, KY, USA; Center for Muscle Biology, University of Kentucky, Lexington, KY, USA; Division of Biomedical Informatics, Department of Internal Medicine, Lexington, KY, USA; Department of Life, Earth and Environmental Sciences, West Texas A&M University, Canyon, TX, USA; NextGen Precision Health, Department of Nutrition and Exercise Physiology, Department of Medical Pharmacology and Physiology, University of Missouri, MO, USA; Department of Athletic Training and Clinical Nutrition, College of Health Science, University of Kentucky, Lexington, KY, USA; Department of Anatomy, Physiology, & Pharmacology, College of Veterinary Medicine, Auburn University, Auburn, AL, USA

## Abstract

Aged stem cells show impaired tissue maintenance, potentially reflecting disruptions in the intercellular communication that coordinates tissue homeostasis. Extracellular vesicles (EVs) are important mediators of this communication, carrying molecular signals from stem cells to surrounding recipient cells to influence tissue function. However, whether age-related changes in EV communication arise from reduced EV production or altered delivery to recipient cell populations remains unclear. We developed a computational framework that distinguishes genuine EV targeting preferences by accounting for cell abundance, generating a single-cell atlas of stem cell EV recipients in vivo. Applying this to muscle stem cells, we reveal that aged tissue maintains EV production while recipient targeting becomes corrupted. Monocytes and macrophages become the dominant EV recipients in aged muscle, and recipients in aged exercise-mimicking mechanically overloaded (MOV) muscle are enriched for phagocytic and inflammatory programs. MOV partially corrects mistargeting in select populations. These findings reframe stem cell aging from reduced EV production to corrupted targeting and provide a quantitative approach for mapping EV communication across stem cell systems.

## Introduction

Stem cells maintain tissue homeostasis through mechanisms including extracellular vesicles (EVs) that carry proteins, RNAs, and lipids to reprogram neighboring cells^1,2^. Across hematopoietic, neural, and mesenchymal systems, EVs coordinate recipient cell responses to metabolic demands and mechanical stress^3–5^. Despite this fundamental role in tissue adaptation, a critical knowledge gap persists regarding which specific cell types receive EVs from stem cells in vivo, how these communication patterns are organized at the tissue level, and whether physiological perturbations or aging reorganize these networks. These limitations exist because tracking EVs from specific cellular sources to their recipients at single-cell resolution has remained technically challenging.

Fluorescent reporters contained in EVs from specific cell types suggest delivery to other cell types^6–12^, but current approaches lack methods to distinguish genuine targeting preferences from baseline cell type abundance. EV-mediated signaling also remains excluded from established single-cell communication frameworks such as computational receptor-ligand analysis. Ex vivo labeling approaches require EV purification and re-injection, introducing artifacts and precluding analysis of native communication networks^11^. Resolving the cellular architecture of EV communication requires integrating cell-type-specific EV labeling in vivo, enrichment of recipient populations, single-cell transcriptomic profiling, and quantitative methods that enable direct comparison with traditional paracrine signaling modalities.

The inability to map EV recipient cell types is particularly consequential for understanding stem cell aging. Prior work established outward stem cell EV signaling in skeletal muscle during mechanical loading^9,13,14^ but how age influences stem cell-derived EV production and targeting remains unclear. Distinguishing EV production or targeting deficits with advanced age requires definitive identification of EV recipients and quantification of cell type-specific communication patterns. Without this resolution, whether stem cell aging represents a production failure or a targeting failure cannot be determined.

Skeletal muscle comprises multiple cell types and its own resident stem cell (muscle stem cell, MuSC) population, offering an ideal system to determine the effect of advanced age on stem cell EV production and targeting. A body of emerging evidence suggests resident MuSCs coordinate tissue adaptation through paracrine signaling to immune and stromal populations^15–18^. Recent evidence establishes MuSCs as critical regulators of niche communication through EVs^9,13,14^. MuSCs are enriched for EV biogenesis machinery^19^, their secreted EVs carry microRNA cargo that influences muscle fiber size^20^, and genetic studies reveal MuSCs influence tissue adaptation independent of fusion to the muscle fiber^8,21^. Aging impairs muscle hypertrophy in response to mechanical overload in mice and humans^22,23^, yet whether EVs are involved, through altered EV production and/or corrupted recipient-level targeting, remains unknown.

Here, we establish a platform for systematic, cell-type-resolved mapping of MuSC EV communication networks in vivo. We generated Pax7-CreERT2; Rosa26-hCD63-copGFP mice enabling tamoxifen-inducible fluorescent labeling of MuSC-derived EVs. We used fluorescence-activated cell sorting to capture GFP+ and GFP- cells and performed single-cell RNA sequencing in muscle from young and aged mice at rest and during mechanical overload, a model of resistance exercise that induces hypertrophy. We developed a UMAP density-based communication scoring method that distinguishes genuine EV targeting preferences from baseline cell type abundance, generating the first comprehensive atlas of stem cell EV recipients in any tissue. Applying this approach, we reveal that aging causes mistargeting of MuSC EVs rather than reducing EV output, reframing stem cell aging EV disruption in vivo as a function of corrupted targeting rather than production failure.

## Results

### Cd63 expression is enriched in MuSCs and upregulated by exercise

Analysis of published single-nucleus RNA-seq data from exercise-trained adult (6-month-old) mouse muscle (GEO: GSE162307) revealed that tetraspanin mRNA expression was elevated following weighted wheel running, with *Cd63* and *Cd81* showing the highest levels (Figure S1A,B). Cell type-specific analysis demonstrated that MuSCs expressed *Cd63* at the highest levels among all muscle-resident populations (Figure S1C). In adult (∼6-month-old) mice subjected to mechanical overload (MOV) as a model of resistance exercise (GEO: GSE235102), *Cd63* was the most responsive tetraspanin gene in MuSCs (Figure S1D) with elevated expression maintained across quiescence, activation, and differentiation, followed by reduced expression during myoblast fusion and in mature myonuclei (Figure S1E). *Cd81* and *Cd9* showed lower expression in MuSCs (Figure S1F,G). These findings support MuSCs as a primary source of exercise-responsive CD63+ EVs in skeletal muscle.

### In vivo MuSC-specific EV tracing enables tracking of intercellular communication

We generated a mouse model with tamoxifen-inducible expression of fluorescently labeled CD63 in MuSCs (Figure S2A). Upon Cre-mediated recombination, human CD63-copGFP incorporates into EVs^6^, enabling fluorescent tracking of MuSC-derived EVs and their recipient cells. Validation confirmed lineage specificity with no detectable expression in non-muscle tissues (Figure S2B), and tamoxifen induced human CD63-copGFP expression did not affect MuSC abundance (Figure S2C).

Fluorescence activated cell sorting (FACS) analysis showed that approximately 70% of VCAM-1+ MuSCs expressed CD63-copGFP following tamoxifen treatment (Figure S2D). FACS-isolated MuSCs cultured for 3 days secreted abundant GFP+ vesicles into the media (Figure S2E). ExoView single-particle imaging confirmed these vesicles contained canonical markers CD81, CD9, and CD63 (Figure S2F), with robust secretion from tamoxifen-treated cells (157,432 ± 8,921 particles/mL) compared to vehicle controls (486 ± 78 particles/mL; p<0.001) (Figure S2G).

### Aging increases EV recipient cell abundance during mechanical overload of muscle

Adult (6 months) and aged (24 months) mice were administered tamoxifen by intraperitoneal injection for 5 consecutive days followed by a 7-day washout, then subjected to 4 days of MOV of the plantaris muscle via synergist ablation or sham surgery (Figure 1A). We specifically chose the 4-day time point to avoid substantial levels of MuSC fusion into the myofibers^9^. We chose to use the MOV model of resistance exercise because it mimics many of the molecular and cellular responses of resistance exercise in humans^24,25^. Plantaris muscles were enzymatically dissociated and GFP+ cells (MuSCs and EV recipients) enriched by FACS before single-cell RNA sequencing. Based on our prior work^9,13,14^, we hypothesized that MuSCs would have the largest communication network (e.g. GFP+ non-MuSC mononuclear cells) in the Adult MOV condition.

**Figure 1:**
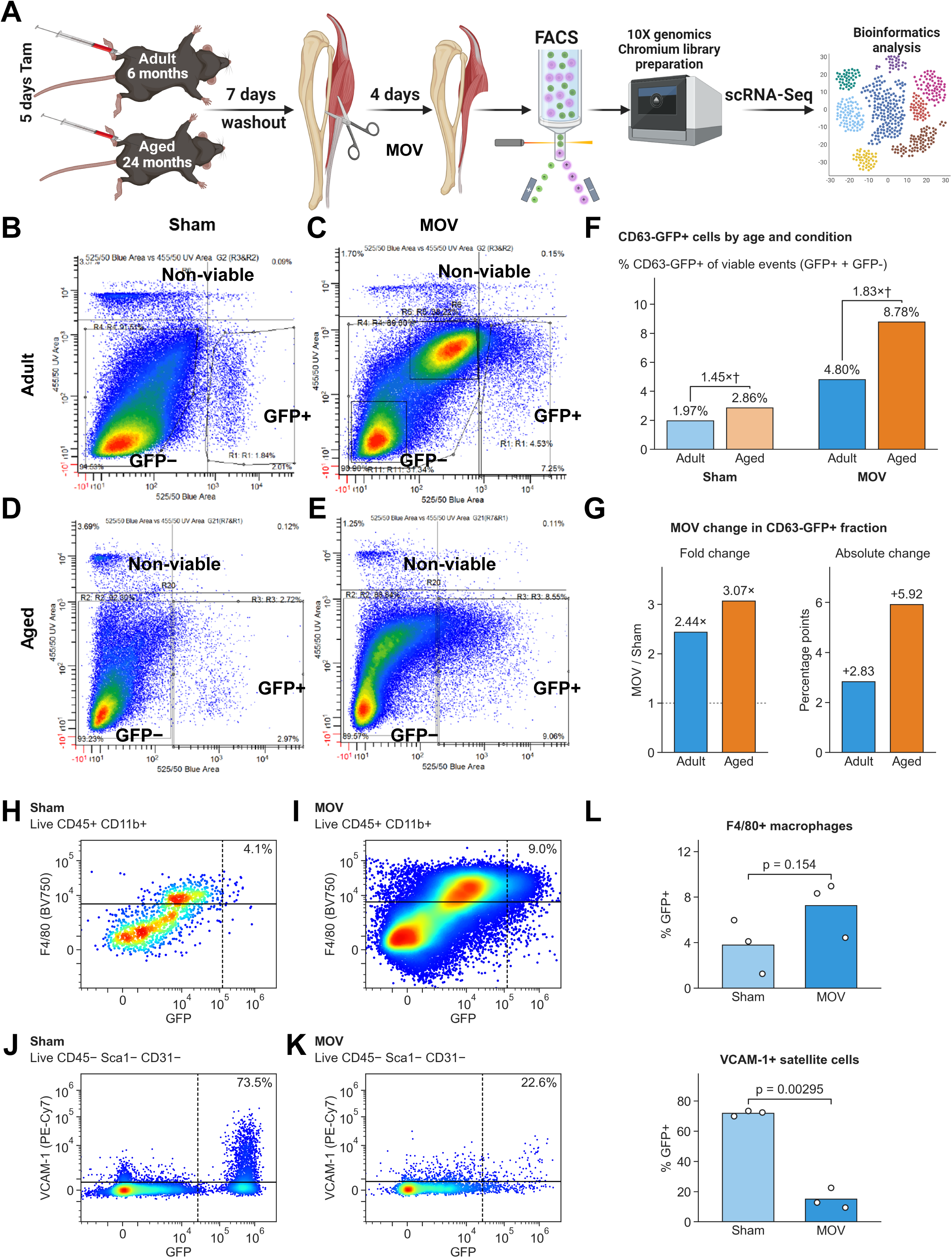
Aging increases EV recipient cell abundance during mechanical overload. A. Experimental design. Adult (6 months) and aged (24 months) Pax7-hCD63-copGFP mice received tamoxifen for 5 days, followed by a 7-day washout and 4 days of mechanical overload (MOV) by synergist ablation or sham surgery. Plantaris muscles were dissociated, sorted into CD63-GFP+ and GFP- fractions by FACS and analyzed by single-cell RNA sequencing. B-E. Representative FACS plots of viable cells, GFP (525/50) against autofluorescence (455/50 UV), with the GFP+ and GFP- sort gates: (B) Adult Sham, (C) Adult MOV, (D) Aged Sham and (E) Aged MOV. F. CD63-GFP+ cells as a percentage of viable events (GFP+ and GFP-) in each condition. Ratios compare Aged with Adult muscle within Sham and within MOV; † adult and aged samples were sorted with different gate templates. G. Change in the CD63-GFP+ fraction with MOV within each age, as fold change (MOV/Sham) and as absolute change (percentage points). Values in F and G come from one sort per condition. H-K. Spectral flow cytometry of muscle from tamoxifen-treated Pax7-hCD63-copGFP mice after sham surgery (H, J) or MOV (I, K), from one representative mouse per group. (H, I) GFP against F4/80 in live CD45+ CD11b+ cells; (J, K) GFP against VCAM-1 (CD106) in live CD45- Sca-1- CD31- cells. Dashed lines, GFP+ threshold (99.5th percentile of vehicle-treated mice); solid lines, lower bound of the F4/80+ or VCAM-1+ gate; values, % GFP+ among F4/80+ macrophages (H, I) or VCAM-1+ satellite cells (J, K). L. Percentage of GFP+ cells among F4/80+ macrophages (top) and VCAM-1+ satellite cells (bottom) after sham surgery or MOV. Bars, mean; points, individual mice (n = 3 per group); two-sided Welch’s t-test. Sham and MOV samples were acquired on consecutive days.

FACS analysis revealed a higher proportion of GFP+ populations with both aging and MOV (Figure 1B-E). In Adult Sham muscle, 2.0% of all viable cells were GFP+, while in Adult MOV, 4.8% of viable cells were GFP+. In Aged Sham muscle, 2.9% of cells were GFP+, while in Aged MOV 8.8% of cells were GFP+ (Figure 1F). The fold-increase in GFP+ cell proportions with MOV relative to Sham was greater in aged muscle (3.1-fold) compared to Adult muscle (2.4-fold) (Figure 1G), contrary to our hypothesis. Higher EV communication with age is unexpected, given the significant decline in MuSC abundance and functional capacity in the plantaris muscle from aged mice ^20^.

Flow cytometry was used in Adult muscle to measure CD63-GFP labeling of F4/80+ macrophages and VCAM-1+ MuSCs. The proportion of F4/80+ macrophages that were GFP+ trended higher with MOV (*p* = 0.154; Figure 1H, I, L). In contrast, MOV led to a marked decrease in the proportion of VCAM-1+ MuSCs that were GFP+ (*p* = 0.003; Figure 1J-L), suggesting that CD63-GFP retained by MuSCs in Sham muscle is exported in EVs with MOV. Because daughter cells of recombined MuSCs inherit the recombined allele and remain GFP+, MuSC proliferation would lower this proportion only if MuSCs that escaped recombination expanded preferentially with MOV, that is, if the MuSCs that export EVs are not the ones that proliferate.

### MuSC EVs target monocytes and macrophages with age-dependent shifts

Single-cell RNA sequencing of sorted cells yielded 49,672 high-quality cells (Figure 2A). Aged MOV constituted a greater proportion of GFP+ recipients than Adult MOV (Figure 2B). Endogenous *Cd63* expression within this dataset confirmed that quiescent MuSCs are among the highest-expressing of the 25 annotated muscle-resident populations, together with fusing myocytes and inflammatory monocyte and macrophage (IMM) cluster 4 (Figure S3; marker genes for each population in Figure S4). Cell type distribution per condition (Figure 2B) orthogonally validated our flow cytometry data (Figure 1H-L). In Adult Sham plantaris, GFP+ cells were almost exclusively MuSCs while in Adult MOV muscle, MuSCs comprised a much lower proportion of GFP+ cells, while monocytes and macrophages comprised the largest proportion of GFP+ cells (Figure 2B). In Aged Sham muscle, a much higher proportion of GFP+ cells were monocytes and macrophages (32%) compared to Adult Sham muscle (<1%), suggesting that in Aged muscle, MuSCs are sending EVs that are being taken up by monocytes and macrophages at rest, independent of any mechanical stimulus (Figure 2B). Similar to Adult muscle, the GFP+ MuSC proportion was lower in Aged MOV compared to Aged Sham.

**Figure 2:**
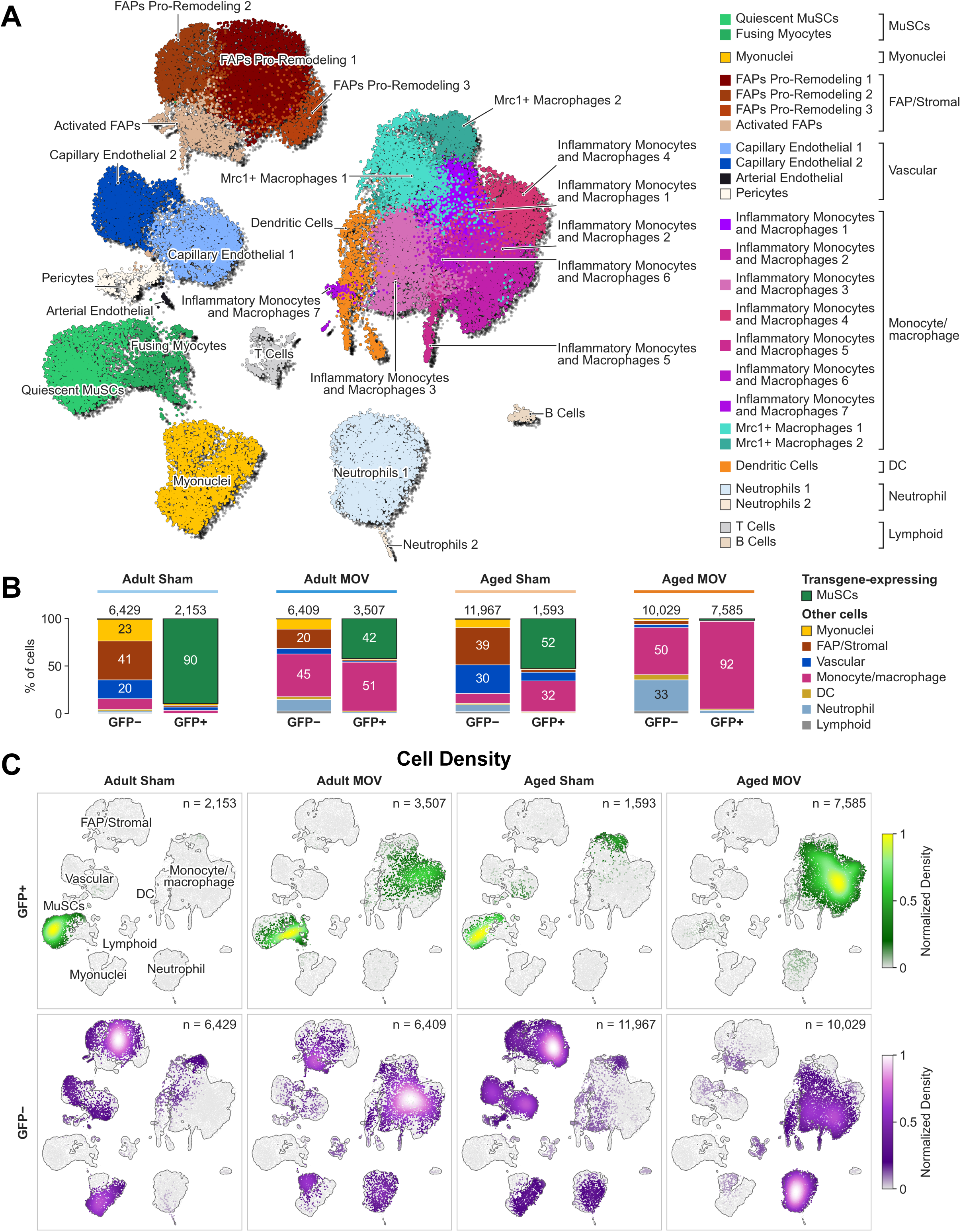
Cell-Type-Resolved Atlas of EV Recipients. A. UMAP of 49,672 cells from eight libraries (one CD63-GFP+ and one GFP- library per condition), colored by the 25 annotated cell types and grouped into MuSCs, myonuclei, FAP/stromal, vascular, monocyte/macrophage, dendritic cell, neutrophil and lymphoid populations. FAPs, fibro-adipogenic progenitors; IMM, inflammatory monocytes and macrophages. B. Composition (% of cells) of the GFP- and GFP+ library of each condition by broad cell group; numbers above the bars are cells per library. MuSCs (quiescent MuSCs and fusing myocytes) express the transgene; all other GFP+ cells are putative EV recipients. C. Density of GFP+ (top) and GFP- (bottom) cells on the UMAP in each condition (Gaussian kernel density, scaled from 0 to 1 within each library); n, cells per library.

However, unlike Adult muscle, 92% of GFP+ cells in Aged MOV were monocytes and macrophages, suggesting monocytes and macrophages are the near-exclusive recipients of MuSC EVs in Aged MOV muscle, similar to our previous observations that MuSC presence is important for immune cell-directed intercellular communication^26^ (Figure 2B).

Cell density visualization further confirmed that GFP+ cells distributed across multiple cell types, with preferential enrichment in specific populations that varied by age and MOV (Figure 2C). We further validated the precision of the EV tracer mouse model by assessing the expression of the copGFP transgene in all cell types (Figure S5). We note that the transgene expression is restricted to MuSCs and fusing myocytes with minimal to no expression in other cells.

### EV communication scores quantify cell type-specific targeting patterns

To quantify which cell types preferentially received MuSC EVs while controlling for baseline abundance, we calculated EV communication scores as the ratio of average cell density in GFP+ populations relative to GFP- populations within UMAP space (Figure 3A-B). This density-based approach distinguishes cell types specifically targeted by EVs from cell types that are simply numerically abundant. Elevated GFP+ density within a transcriptomic cluster indicates enrichment of that cell type among EV recipients.

**Figure 3:**
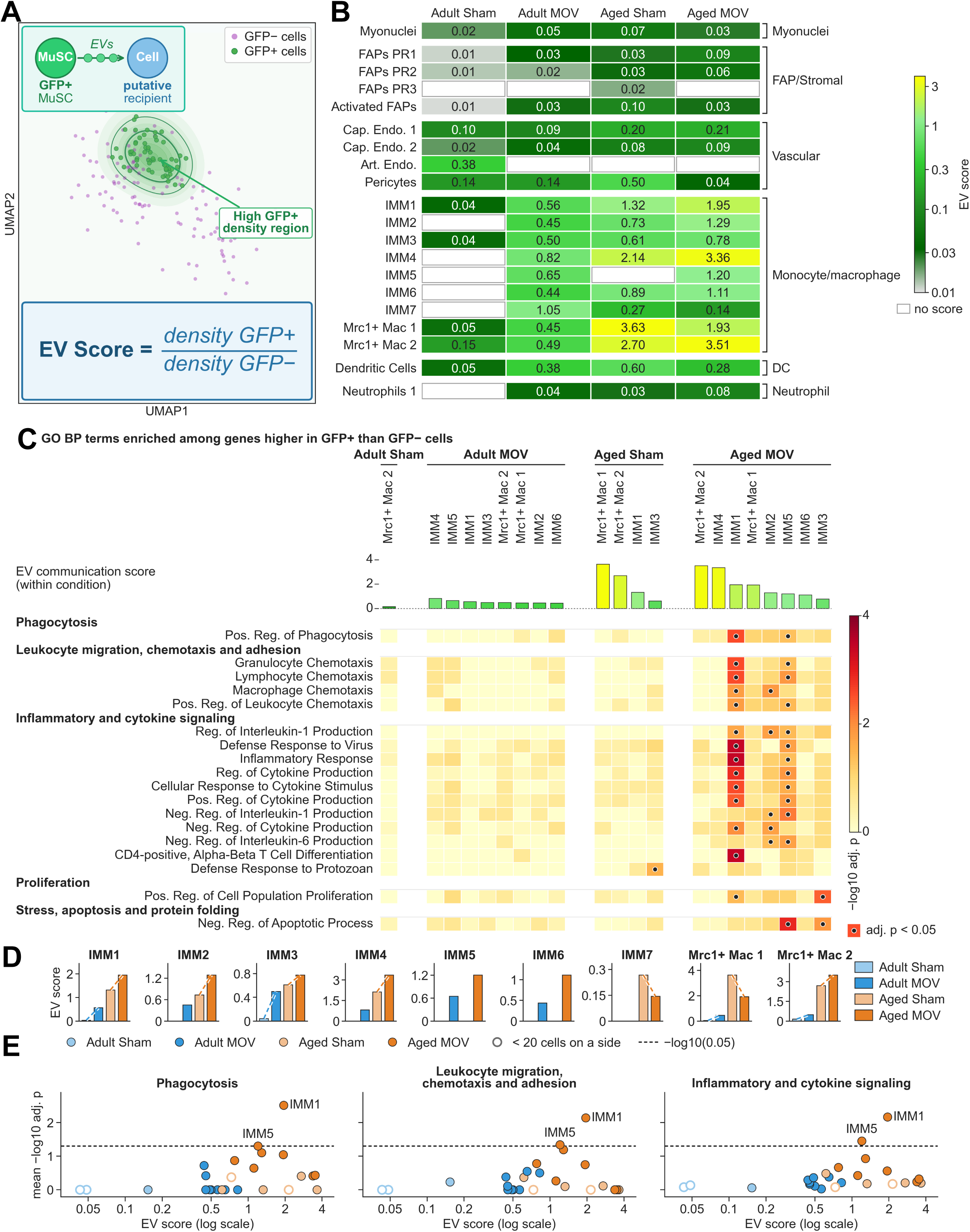
EV communication scores quantify cell type-specific targeting patterns. A. Schematic of the EV communication score: for each cell type and condition, the mean UMAP density of its GFP+ cells divided by the mean UMAP density of its GFP- cells. B. EV communication scores of putative recipient cell types (MuSCs and fusing myocytes excluded) in each condition, colored on a logarithmic scale with values printed. White, no score (fewer than 5 cells or no GFP+ cells). C. GO Biological Process terms (Enrichr, GO_Biological_Process_2026) enriched among genes higher in GFP+ than in GFP- cells of each IMM and Mrc1+ macrophage cluster in each condition with at least 20 GFP+ and 20 GFP- cells. Columns are ordered within each condition by EV communication score (bars above, colored as in B), and rows are grouped into five categories. Color, −log10 adjusted p; dots, adjusted p < 0.05. D. EV communication scores of IMM1-7 and Mrc1+ Mac 1 and 2 in each condition. Dashed lines connect Sham and MOV within each age; scores resting on fewer than 5 GFP+ cells are not drawn. E. Mean −log10 adjusted p of the terms of three categories in C plotted against the EV communication score (log scale) for each cluster and condition. Dashed line, −log10(0.05); open circles, fewer than 20 cells on one side (not shown in C); labeled points lie above the dashed line. Each condition is one GFP+ and one GFP- library, so comparisons in B-E are descriptive.

The highest EV communication scores were observed in Aged and MOV IMM/macrophage subtypes, indicating that advanced age and MOV each increase EV uptake in these cell types (Figure 3B). This pattern of EV uptake suggests cell type-specific targeting of EV uptake. We used Biological Process enrichment to understand mechanisms of EV uptake and potential downstream functions of these immune cell types that follow EV uptake (Figure 3C). We binned biological pathways into functional categories to assess how pathway enrichment related to EV scores across clusters within individual samples. Significant enrichment was concentrated in Aged MOV muscle, where genes expressed at a higher level in GFP+ cells of IMM1 and IMM5 were enriched for phagocytosis, leukocyte chemotaxis, and inflammatory and cytokine signaling terms; mean enrichment in each of these three categories exceeded the significance threshold only for these two clusters (Figure 3C, E).

MOV increased EV scores across nearly all IMM/Mrc1+ macrophage clusters in both Adult and Aged samples. The exceptions were IMM7 and Mrc1+ Mac 1, in which MOV increased EV scores in Adult muscle but decreased EV scores in Aged muscle (Figure 3B, D). Thus, in most IMM/Mrc1+ macrophage populations, MOV further augmented rather than reversed the age-associated increase in EV scores.

Outside the IMM/Mrc1+ macrophage clusters, EV communication scores were below 1 for every population in every condition, indicating that these cell types were under-represented among GFP+ relative to GFP- cells (Figure 3B). Within this low range, pericytes (Adult Sham 0.14, Aged Sham 0.50, Aged MOV 0.04), activated FAPs (0.01, 0.10, 0.03), and dendritic cells (0.05, 0.60, 0.28) had higher EV scores in Aged than in Adult Sham muscle, with MOV reducing these scores in Aged muscle (Figure 3B). In contrast, the higher EV scores of capillary endothelial cells in Aged muscle persisted with MOV (Cap. Endo. 1: 0.10 and 0.09 in Adult Sham and MOV, respectively vs. 0.20 and 0.21 in Aged Sham and MOV; Cap. Endo. 2: 0.02 and 0.04 vs. 0.08 and 0.09, respectively). Similarly, EV scores in pro-remodeling FAPs 1 and 2 remained elevated or increased with MOV, ranging from 0.01-0.03 in Adult muscle to 0.03-0.09 in Aged muscle (Figure 3B). Thus, MOV partially attenuated age-associated differences in EV scores in pericytes, activated FAPs, and dendritic cells, but not in capillary endothelial cells, pro-remodeling FAPs, or IMM/Mrc1+ macrophages.

### GFP+ cell density differs in composition and transcriptional identity between Adult and Aged mechanically overloaded muscle

GFP+ cell-enriched regions among IMM/Macrophage subtypes were predominantly composed of cells from MOV samples in both Adult (MOV cells Log_2_ fold enrichment: 7.73) and Aged (MOV Log_2_ fold enrichment: 3.44) muscle (Figure 4A). In adult MOV muscle, 93% of cells within the GFP+ enriched region was comprised of IMM1 (29%) and IMM4 (64%). In contrast, Aged MOV muscle exhibited greater IMM/macrophage subtype diversity, comprising IMM1 (48%), IMM2 (21%), IMM4 (19%), and Mrc1+ Macrophages (11%) (Figure 4A). This shift in cellular composition suggests that advanced age may influence either cell-type specific EV targeting or downstream transcriptional identity of EV recipients. Differential expression analysis comparing GFP+ enriched regions between Adult and Aged MOV muscle revealed distinct transcriptional signatures. In Adult muscle, enriched genes were related to translation, mitochondrial translation, and mitochondrial function (Figure 4B-C). In contrast, enriched pathways in Aged muscle, were associated with regulation of immune cell activity (Figure 4B-C). Together, these data suggest that EV recipients in Adult muscle exhibit transcriptional programs related to metabolic and translational activity, whereas EV recipient cells in Aged muscle exhibit a more pronounced inflammation regulatory response.

**Figure 4:**
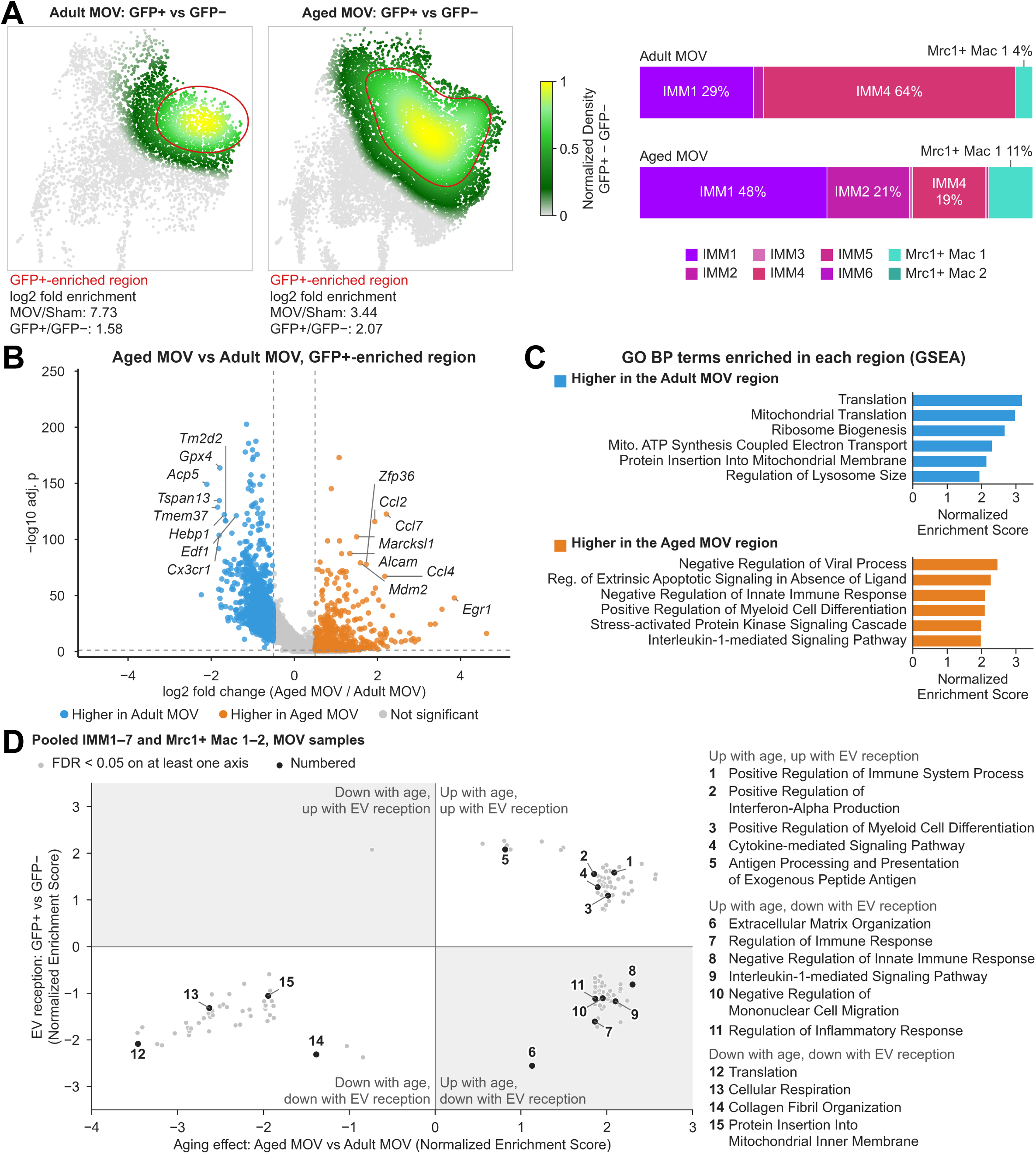
GFP+ cell density differs in composition and transcriptional identity between Adult and Aged mechanically overloaded muscle. A. Left, differential density of GFP+ over GFP- cells (GFP+ minus GFP-, scaled to its maximum) in the monocyte/macrophage region of the UMAP in Adult MOV and Aged MOV muscle, over the UMAP positions of all cells (gray). Red line, GFP+-enriched region (the 0.5 contour); below each map, log2 fold enrichment of cells inside the region for MOV over Sham and for GFP+ over GFP-. Right, cluster composition of the GFP+ non-MuSC cells inside each region. B. Differential expression between GFP+ non-MuSC cells of the Aged MOV and Adult MOV GFP+-enriched regions (two-sided Wilcoxon rank-sum test; colored, adjusted p < 0.05 and |log2 fold change| ≥ 0.5); the top genes on each side are labeled. C. Preranked gene set enrichment analysis (GSEA) of GO Biological Process terms on the genes in B ranked by log2 fold change: normalized enrichment scores of selected terms higher in the Adult MOV (blue) or Aged MOV (orange) region (all FDR < 0.05). D. Preranked GSEA of the pooled IMM1-7 and Mrc1+ Mac 1 and 2 cells of the MOV samples: normalized enrichment score for aging (Aged MOV versus Adult MOV; x) and for EV reception (GFP+ versus GFP- cells; y). Gray points, terms with FDR < 0.05 on at least one axis; numbered points, selected terms listed at right by quadrant. Comparisons rest on one library per fraction and condition and are descriptive.

To further understand how EV reception and age differentially influence immune cell activity with MOV, we plotted gene set enrichment analysis (GSEA) normalized enrichment scores between Aged and Adult cells and between GFP+ and GFP- cells within MOV IMM/Macrophage clusters (Figure 4D). Pathways generally associated with immune cell activity and its regulation (Positive Regulation of Immune System Process, Positive Regulation of Interferon-Alpha Production, Positive Regulation of Myeloid Cell Differentiation, Cytokine Mediated Signaling Pathway, and Antigen Processing and Presentation of Exogenous Peptide Antigen) were enriched with both Age and EV reception. These findings suggest that advanced age and MOV-dependent EV reception are accompanied by enrichment of several immune-associated pathways.

MuSC-derived EVs have been shown to downregulate gene expression in fibrogenic cells during MOV^13,14^. Consistent with these findings, we found that downregulated pathways associated with EV reception included Extracellular Matrix Organization. Additionally, EV reception was associated with downregulated inflammatory and immune cell processes, including Regulation of Immune Response, Negative Regulation of Innate Immune Response, Interleukin-1-Mediated Signaling Pathway, Negative Regulation of Mononuclear Cell Migration, and Regulation of Inflammatory Response (Figure 4D). These findings suggest that EV reception may selectively attenuate age-associated inflammatory transcriptional programs within IMM/macrophage populations.

Interestingly, the top pathways enriched in the GFP+ cell-enriched region of Adult relative to Aged MOV muscle were Translation and Mitochondrial Translation (Figure 4C). In the pooled MOV IMM/macrophage comparison (Figure 4D), Translation, Cellular Respiration, and Protein Insertion Into Mitochondrial Inner Membrane were lower in Aged than in Adult cells and also lower in GFP+ than in GFP- cells, although only Translation reached significance on both axes. Thus, the higher translational signature of the Adult GFP+ region is consistent with an effect of age rather than of EV reception, which was associated with lower expression of translational genes. Collagen Fibril Organization was also lower in GFP+ than in GFP- cells (Figure 4D).

Together, these findings suggest that the transcriptional response associated with EV reception is context-dependent, encompassing modulation of immune activity, suppression of fibrogenic pathways, and reduced enrichment of translational and mitochondrial processes.

## Discussion

Using MuSC-specific EV tracing combined with single-cell transcriptomics, we reveal that aging fundamentally reorganizes stem cell-derived EV-dependent intercellular communication through recipient-level retargeting rather than reduced signaling output. Cells in aged muscle show enhanced EV uptake with preferential capture by inflammatory monocytes and macrophages.

To investigate whether an exercise intervention can correct age-related mistargeting, we used mechanical overload as a model of resistance exercise. As identified by our EV communication score, this intervention partially corrects age-associated EV mistargeting in dendritic cells, activated FAPs, and pericytes but not in monocytes, macrophages, capillary endothelial cells, or pro-remodeling FAPs. These findings identify corrupted EV communication as a feature of muscle aging and establish that cell type-specific responsiveness determines the capacity for communication network remodeling.

Previous in vivo EV-tracking studies, mostly outside skeletal muscle, tracked organ-level EV biodistribution^11,12^ or required ex vivo labeling and re-injection^7^. Cell-type-specific EV reporters with single-cell approaches have identified recipient populations in brain^6^ and muscle^8,9^ but lacked quantitative methods to distinguish genuine targeting preferences from baseline cell abundance. Traditional approaches compare GFP+ versus GFP- cells to identify differentially expressed genes, applying bulk-sequencing techniques to single-cell data. However, single-cell transcriptomics capture high-dimensional cell state space that allows for more than simple group comparisons. Our framework operates in transcriptomic space, measuring GFP+ and GFP- cell density across this landscape to quantify what transcriptional states are enriched with EV recipients. This conceptual shift from comparing groups to analyzing density in transcriptomic space enables systematic mapping of EV communication networks at single-cell resolution.

Stem cell aging research has focused on declining regenerative capacity and reduced paracrine output^27,28^. Our findings challenge this by demonstrating that aging redirects signals to different recipients rather than reducing production, reframing the problem as signal routing. Our single-cell data offer a first clue to how this rerouting arises: aged MuSCs expressed endogenous *Cd63* at levels similar to or slightly above those of adult MuSCs, and copGFP transcripts were detected in fewer aged than adult GFP+ MuSCs (Figures S3 and S5). The larger share of non-MuSC recipients in aged muscle is therefore unlikely to reflect greater reporter expression by aged MuSCs and points instead to recipient-side differences, such as the phagocytic programs enriched in aged recipients (Figure 3C). The principle likely extends across stem cell systems. Neural stem cells signal to astrocytes via EVs to regulate neurogenesis^6^, hematopoietic stem cells coordinate inflammation through EV transfer^4^, and mesenchymal stem cells influence bone homeostasis via EV delivery^3^. If aging similarly redirects targeting in these systems, this may explain why tissues decline despite transcriptionally competent stem cells^15^, and why stem cell therapies show variable outcomes.

The preferential capture of MuSC EVs by inflammatory monocytes and macrophages occurs predominantly in aged muscle. In Aged MOV muscle, EV recipients in IMM1 and IMM5 were enriched for phagocytosis, chemotaxis, and cytokine signaling genes relative to non-recipients of the same clusters. Genes higher in these recipients included *Gas6*, which bridges exposed phosphatidylserine to phagocytic receptors, and the uptake receptors *Siglec1* (IMM1) and *Mrc1* and *Stab1* (IMM5), suggesting that recipient uptake machinery contributes to this specificity.

Phagocytosed EVs are trafficked to phagolysosomes, however, intact GFP fluorescence in sorted recipients indicates that the EV-associated label is not degraded, but rather phagocytosis serves as a mode of EV uptake in Aged immune cells with potentially impaired lysosomal activity. Aging may alter EV surface composition^29^ or macrophages may upregulate scavenger receptors^30^ that preferentially capture EVs, establishing a feed-forward loop where aged MuSCs produce EVs that preferentially target inflammatory immune cells, amplifying inflammatory signaling^31,32^. Whether MuSC EVs induce this inflammatory state or inflammatory cells selectively capture EVs determines whether this represents corrupted regulation or maladaptive signaling. Breaking this cycle may require targeting recipient uptake machinery or MuSC EV cargo.

The mechanical overload response mimicking resistance exercise reveals hierarchies of communication plasticity in aged tissue. Pericytes showed the strongest reversal of EV scores. This coordinated response between MuSCs and pericytes during overload^33–35^ suggests that mechanotransduction couples to endocytic regulation in specific cell types^36–38^. Responsive populations may express transcriptional programs linking mechanical signaling to uptake machinery, while resistant populations may occupy inflammatory niches that override exercise effects. In contrast, capillary endothelial cells and pro-remodeling FAPs maintain altered targeting regardless of mechanical stimulus. The persistence of altered targeting in capillary endothelium is particularly consequential given its role in coordinating angiogenic remodeling during hypertrophic adaptation^39^. This may explain why aged muscle shows blunted angiogenic responses to training^22,23,40^, and if exercise cannot normalize endothelial EV uptake, the vascular remodeling required for hypertrophy remains compromised.

This study establishes a generalizable platform for mapping EV communication networks across stem cell systems. The conceptual advance of analyzing EV communication at the level of transcriptomic states rather than through pairwise GFP+/GFP- comparisons applies universally across EV labeling strategies and tissue contexts. Critically, this framework can integrate EV uptake with receptor-ligand signaling analysis, enabling simultaneous interrogation of multiple communication modalities within the same cells. This multi-modal capability is expandable: the approach can incorporate additional EV tracers (CD81, CD9), alternative Cre lines for different cell sources, and complementary signaling pathway analyses. The modular design combines genetic EV labeling, recipient enrichment, and single-cell transcriptomics with density-based scoring that distinguishes genuine targeting from numerical abundance. This framework is immediately applicable to any dissociable tissue, enabling systematic investigation of how EV communication networks organize and reorganize across development, aging, disease, and therapeutic intervention. We envision this approach catalyzing studies that map EV mistargeting in neural, hematopoietic, and mesenchymal stem cell systems and strategies for normalizing communication networks in aged and/or diseased tissues.

### Limitations of the study

Our findings establish that aging redirects EV targeting rather than reducing output, but the correlational nature of this study leaves the causal relationship between mistargeting and tissue dysfunction unresolved. Whether corrupted communication drives age-related decline or reflects it requires future intervention studies. Monitoring signals from MuSCs outward but not incoming EV signals prevented us from distinguishing whether MuSCs initiate communication breakdown or respond to altered niche signals. Our acute mechanical overload model captures immediate network remodeling but cannot address whether these changes persist with chronic training or require sustained mechanical stimulus for maintenance. Due to the alteration of overall cellular composition of muscle with age, both cellular composition and shifts in targeting preference likely contribute to the observed patterns. Finally, without characterizing EV cargo composition, we cannot determine whether age-related mistargeting reflects altered EV surface properties, changes in recipient uptake machinery, or both. These constraints do not diminish the finding that aging reorganizes EV targeting at the recipient level, but they define the boundaries of mechanistic interpretation and therapeutic translation.

## Methods

### Ethics statement

All animal procedures were approved by the University of Kentucky Institutional Animal Care and Use Committee and performed in accordance with NIH guidelines for the care and use of laboratory animals.

### Mouse housing

Mice were housed in a specific pathogen-free facility at 20-24°C with 40-60% humidity on a 12:12 hour light:dark cycle. Animals had ad libitum access to standard rodent chow (Teklad 2918, Envigo) and autoclaved water.

### Mouse strains

**Pax7-hCD63-copGFP reporter mice** were generated by crossing Pax7^CreERT2/CreERT2^ mice (B6.129-Pax7^tm2.1(cre/ERT2)Fan^/J, JAX Stock #017763) with Rosa26^hCD63-copGFP/hCD63-copGFP^ mice (C57BL/6-Gt(ROSA)26Sortm1(CAG-CD63/copGFP)Yoy/J, JAX Stock #039508). The Rosa26^hCD63-copGFP^ allele contains a loxP-flanked STOP cassette upstream of human CD63 fused to copepod GFP (copGFP) and a 6xHis tag. Following tamoxifen-induced Cre recombinase activity, the STOP cassette is excised, enabling MuSC-specific expression of the hCD63-copGFP fusion protein. Mice were maintained as compound heterozygotes (Pax7^CreERT2/+^; Rosa26^hCD63-copGFP/+^) on a C57BL/6J genetic background.

### Age groups and sample size

Single-cell RNA sequencing used adult (5-6 months old) and aged (24 months old) male mice. For each Age × Condition group, plantaris muscles were pooled for one sort, giving one GFP+ and one GFP- library per group (eight libraries); sex was confirmed from sex-chromosome transcripts in every library. No sample-size calculation was performed. Mice used for reporter characterization and flow cytometry are described in the corresponding sections.

### Tamoxifen administration

Tamoxifen (Sigma T5648) was dissolved in absolute ethanol at 100 mg/mL with heating to 37°C, then diluted 1:10 in sunflower seed oil to a final concentration of 10 mg/mL (10% ethanol). Mice received intraperitoneal injections of tamoxifen (100 mg/kg body weight) or vehicle (10% ethanol in sunflower seed oil) once daily for 5 consecutive days. A 7-day washout period was implemented before all downstream experiments to allow clearance of tamoxifen. Body weight was monitored daily during treatment.

### Synergist ablation surgery

Bilateral synergist ablation was performed to induce mechanical overload of the plantaris muscle. Mice were anesthetized with 3-5% isoflurane in 100% oxygen and maintained at 1.5-2.5% isoflurane. The surgical site was shaved and disinfected with alternating applications of 70% ethanol and povidone-iodine. A lateral incision (1.0-1.5 cm) was made on both hindlimbs, and the gastrocnemius and soleus muscles were exposed and surgically excised (approximately one-third of muscle mass) while preserving the neurovascular bundle. Sham surgeries included all steps (anesthesia, incision, muscle exposure) except muscle excision. Incisions were closed with absorbable sutures for muscle fascia and non-absorbable sutures for skin.

Postoperative analgesia consisted of buprenorphine (0.05-0.1 mg/kg, subcutaneous) administered immediately post-surgery and every 8-12 hours for 48 hours. Mice were monitored until recovery from anesthesia and daily thereafter for mobility and signs of distress. Animals were euthanized 4 days post-surgery via intraperitoneal injection of sodium pentobarbital (150 mg/kg) followed by cervical dislocation.

### Tissue processing for flow cytometry

Plantaris muscles were rapidly dissected, weighed, and rinsed in ice-cold HBSS. Tissues were minced into 1-2 mm pieces and transferred to 50 mL tubes containing 10 mL digestion medium: DMEM/F-12 with 2% FBS, 1% penicillin-streptomycin, and collagenase type II (1000 U/mL).

Digestion was performed at 37°C in a shaking water bath (150 rpm) for 90 minutes with trituration every 30 minutes. Digestion was terminated by adding 30 mL DMEM/F-12 with 10% FBS. Cell suspensions were filtered through 70 μm nylon strainers and centrifuged at 500 × g for 5 minutes at 4°C. Supernatant was aspirated, leaving approximately 4 mL of cell pellet.

### Fluorescence-activated cell sorting (FACS)

Single-cell suspensions were resuspended in FACS buffer (PBS with 2% FBS and 1 mM EDTA) at 5×10^6^ cells/mL. Cells were incubated with Fc Block (anti-CD16/CD32, 1:100) for 10 minutes on ice, then stained with fluorophore-conjugated antibodies for 30 minutes at 4°C in the dark: VCAM-1-APC (1:200), CD31-PE (1:200), CD45-PE (1:200), and Sca-1-PE (1:200).

MuSCs were identified as VCAM-1+/CD31-/CD45-/Sca-1-. DAPI (1 μg/mL) was added immediately before sorting to exclude dead cells. Cells were sorted into GFP+ and GFP- populations using an iCyt Synergy SY3200 cell sorter (Sony Biotechnology). Forward and side scatter parameters were used to exclude debris and doublets. Post-sort purity was verified by reanalysis and consistently exceeded 95%.

### Spectral flow cytometry

Muscle from adult Pax7-hCD63-copGFP mice treated with tamoxifen and subjected to MOV (n = 3) or sham surgery (n = 3), and from vehicle-treated sham mice (n = 3), was digested as above, stained with Zombie NIR viability dye and a panel including antibodies against CD45 (BUV395), CD11b (BV605), F4/80 (BV750), Sca-1 (PE-Cy5), CD31 (APC) and CD106/VCAM-1 (PE-Cy7), and acquired on a Cytek Aurora spectral cytometer at the University of Kentucky Flow Cytometry and Immune Monitoring Core; copGFP was resolved after spectral unmixing with autofluorescence extraction. MOV and sham samples were acquired on consecutive days. Gates set in FlowJo (v10.10) were reproduced with FlowKit (v1.3.2): single live CD45+ CD11b+ cells were gated for F4/80+ macrophages, and single live CD45- Sca-1- CD31- cells for VCAM-1+ satellite cells. The GFP+ threshold for each parent population was the 99.5th percentile of GFP fluorescence in the pooled vehicle-treated mice, excluding a discrete GFP-bright population of tamoxifen-independent recombination among CD45- Sca-1- CD31- cells. The percentage of GFP+ cells among F4/80+ macrophages and among VCAM-1+ satellite cells was compared between sham and MOV mice by two-sided Welch’s t-test.

### MuSC culture and exosome collection

Freshly sorted MuSCs were plated on collagen type I-coated dishes at 5×10^4^ cells per well (6-well format) in Ham’s F-10 medium with 20% exosome-depleted FBS and 2.5 ng/mL basic FGF. Cells were cultured at 37°C with 5% CO₂. Upon reaching 80-90% confluence (48-72 hours), cells were washed twice with PBS and switched to serum-free Ham’s F-10 for 48 hours.

Conditioned media was collected and subjected to sequential centrifugation at 4°C: 500 × g (10 min), 2,000 × g (20 min), and 10,000 × g (30 min). Clarified supernatant was aliquoted and stored at −80°C.

### ExoView tetraspanin analysis

Exosome characterization was performed using the ExoView R100 platform with mouse tetraspanin capture chips. Chips containing immobilized antibodies against CD9, CD63, CD81, and IgG (isotype control) were equilibrated in PBS for 30 minutes. Conditioned media (50 μL) was mixed 1:1 with incubation buffer and loaded onto chips (35 μL per chip). Plates were sealed and incubated overnight at room temperature with gentle shaking. Chips were washed three times and incubated with fluorescent detection antibodies (1:500 in blocking buffer): anti-CD9-CF488, anti-hCD63-CF647, and anti-CD81-CF555. After 1 hour at room temperature, chips were washed, dried, and scanned using the ExoView R100 scanner. Data were analyzed using ExoView Analyzer v3.0 software with fluorescence detection mode.

### Single-cell RNA sequencing library preparation

Sorted cells from each experimental group (YSham_GFP, YSham_noGFP, YOV_GFP, YOV_noGFP, ASham_GFP, ASham_noGFP, AOV_GFP, AOV_noGFP; one GFP+ and one GFP- library per Age × Condition from a single pooled sort) were immediately resuspended in PBS with 0.04% BSA. Cell concentration and viability were determined using trypan blue exclusion (>85% viability required). Cells were processed using the Chromium Controller (10x Genomics) with the Chromium Single Cell 3’ Kit v3.1 according to the manufacturer’s protocol (target recovery: 10,000 cells per sample). cDNA libraries were constructed and sequenced on an Illumina NovaSeq X Plus platform (target depth: 50,000 reads per cell).

### Primary scRNA-seq data processing

Raw sequencing data were processed using Cell Ranger v9.0.0 with default parameters. A custom reference genome was generated by adding the copGFP transgene sequence to the mm39 reference genome (GRCm39). Reads were aligned to this custom reference, and gene-barcode matrices were generated by counting unique molecular identifiers (UMIs) for confidently mapped reads with valid barcodes.

### Quality control, filtering, and doublet removal

All downstream analyses were performed using Scanpy v1.9.6 in Python v3.10.12 unless otherwise specified. For each sample independently, genes expressed in fewer than 10 cells were filtered prior to analysis. Quality control metrics were calculated for mitochondrial genes (gene names starting with ‘mt-’), hemoglobin genes (containing ‘^Hb[^(P)]’), and ribosomal genes (matching ‘^Rp[sl]’) using Scanpy’s calculate_qc_metrics function.

Doublets were detected using the scvi-tools v1.4.0.post1 framework. For each sample, highly variable genes were identified using the Seurat v3 method (with cell_ranger as fallback if numerical issues occurred), retaining the top 3,000 genes. An scVI variational autoencoder was trained on each sample independently using default architecture parameters for 100 epochs with early stopping. SOLO doublet classification models were then initialized from the trained scVI models and trained for 100 epochs with early stopping. Cells were classified as doublets when the difference between doublet and singlet probabilities exceeded 0.15, providing a conservative threshold to minimize false negatives.

Following doublet removal, cells were filtered based on multiple quality criteria applied to each sample. Cells were retained if they expressed at least 300 genes and lay between the 2nd and 98th percentiles of genes per cell within their sample, with mitochondrial content below 10%, hemoglobin content below 10% and ribosomal content below 50% of total UMI counts. After applying these filters, all samples were concatenated using an outer join with unique observation names. A final gene filtering step retained only genes present in at least 10 cells across the combined dataset. This filtering pipeline yielded 49,672 cells and 31,038 genes from 69,074 cell-associated barcodes across the eight libraries.

### Normalization and batch integration

Raw counts were stored in adata.layers[’counts’]. For highly variable gene selection, expression data were normalized to 10,000 counts per cell and log-transformed. Batch-aware highly variable gene selection identified 3,000 top genes using the Seurat v3 flavor on raw counts with Sample as the batch key.

Batch integration was performed using scvi-tools v1.4.0.post1 configured with raw counts from layers[’counts’] and Sample as the batch key. The scVI model used default architecture parameters including one hidden layer with 128 nodes, a latent space of 10 dimensions, and zero-inflated negative binomial likelihood. The model was trained with default settings and early stopping based on validation evidence lower bound (ELBO). The integrated latent representation was stored in adata.obsm[’X_scVI’].

A k-nearest neighbor graph was constructed on the scVI latent space with 15 neighbors. UMAP embedding was generated using default parameters. Leiden clustering was performed at resolution 0.8.

### Cell type annotation

Cell type-specific marker genes were compiled from three curated databases: McKellar et al. 2021 mouse skeletal muscle single-cell atlas, PanglaoDB comprehensive marker database, and CellMarker 2.0. A total of 46 cell type signatures were defined across muscle lineage populations (quiescent MuSCs, activated MuSCs, committed myoblasts, fusing myoblasts, Type IIb and IIx myofibers), stromal and mesenchymal populations (FAPs and subtypes, fibroblasts, adipocytes, tenocytes), endothelial populations (arterial, capillary, venous, and lymphatic endothelial cells, pericytes, smooth muscle cells), immune-myeloid populations (macrophages, M1 and M2 macrophages, inflammatory monocytes, dendritic cells, neutrophils), immune-lymphoid populations (T cells, CD4+ and CD8+ T cells, B cells, NK cells, plasma cells), and neural populations (Schwann cells).

For each cell type signature, expression scores were calculated using Scanpy’s score_genes() function. Only genes present in the dataset were used, with a minimum requirement of at least 2 valid markers per cell type. The control gene set size was set to the minimum of 50 or 5 times the number of marker genes. Mean cell type scores were calculated for each cluster, and clusters were assigned the cell type with the highest mean score. For multiple clusters sharing the same base cell type, sequential numbers were assigned based on confidence score ranking. For display, the inflammatory monocyte clusters are named Inflammatory Monocytes and Macrophages 1-7 (IMM1-7), the M2 macrophage clusters Mrc1+ Macrophages 1 and 2 (Mrc1+ Mac 1 and 2), and the cluster scoring highest for the type IIa myofiber signature Myonuclei (marker genes in Figure S4).

Cluster-specific markers were identified using Scanpy’s rank_genes_groups() function with the Wilcoxon rank-sum test and calculation of the fraction of cells expressing each gene. Genes with adjusted p-value <0.05 and log₂ fold-change >0.5 were considered significant cluster markers.

### EV Communication Score Calculation

To quantify cell type-specific EV uptake while controlling for baseline cell type abundance, we developed an EV communication score based on the ratio of cell densities in GFP+ versus GFP- populations. This metric addresses the confounding effect where numerically abundant cell types may appear enriched in GFP+ populations simply due to their overall prevalence rather than preferential EV uptake.

For each cell type *i* in experimental condition *j* (where *j* ∈ [Adult Sham, Adult MOV, Aged Sham, Aged MOV], the communication score was calculated as:

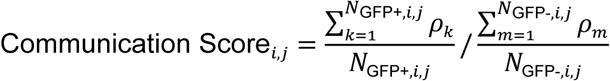

where *ρ_k_*is the UMAP-based cell density for the *k*-th GFP+ cell of type *i* in condition *j*, *N*_GFP+,*i*,*j*_is the total number of GFP+ cells of type *i* in condition *j*, *ρ_m_*is the density for the *m*-th GFP- cell of the same type and condition, and *N*_GFP-,*i*,*j*_is the total number of GFP- cells of type *i* in condition *j*.

Cell densities were computed using the scanpy sc.tl.embedding_density() function on UMAP coordinates. This function calculates Gaussian kernel density estimates using scipy.stats.gaussian_kde with Scott’s rule for automatic bandwidth selection. For each cell, the local density reflects the concentration of cells from its group (GFP+ or GFP-) in the two-dimensional UMAP embedding space. Importantly, density values are scaled between 0 and 1 within each group (GFP+ and GFP-), making them directly comparable for ratio calculation.

These individual cell density values were then averaged separately for GFP+ and GFP- populations within each cell type and experimental condition. Scores were not computed for cell types with fewer than 5 cells or no GFP+ cells in a condition (shown as no score in Figure 3B), and scores resting on fewer than 5 GFP+ cells are not drawn in Figure 3D.

A communication score >1.0 indicates that a cell type is more densely represented (or more tightly clustered) in the GFP+ population compared to the GFP- population, suggesting preferential EV uptake beyond what would be expected from baseline abundance. Conversely, scores <1.0 indicate relative depletion in EV recipient populations. This normalization is critical because it distinguishes between cell types that receive EVs due to high abundance (which would show similar densities in both GFP+ and GFP- populations, yielding scores ≈1.0) versus cell types that are specifically targeted by MuSC EVs (yielding scores >1.0).

MuSCs serve as a positive control in this analysis, as they express the CD63-copGFP transgene and are the source of labeled EVs. Consequently, MuSCs consistently show the highest communication scores across all conditions, reflecting transgene expression in tamoxifen-treated MuSCs (as shown in Figure S2D, approximately 70% of MuSCs express CD63-copGFP following tamoxifen treatment). The elevated communication scores in other cell types (particularly monocytes and macrophages) are consistent with EV uptake from MuSCs rather than transgene expression.

Communication scores were calculated separately for each of the four experimental conditions to assess how EV targeting patterns change with age and mechanical stimulation. The use of UMAP-based density rather than simple cell counts provides several advantages. First, UMAP coordinates capture the high-dimensional transcriptomic relationships between cells, such that cells with similar gene expression profiles cluster together. Therefore, density in UMAP space reflects both cell type identity and transcriptional state. Second, by comparing GFP+ versus GFP- densities within the same UMAP space, we control for baseline cell type abundance while identifying populations enriched among EV recipients. Third, MuSCs serve as an internal positive control: they express the CD63-copGFP transgene and therefore show the highest communication scores by design, validating that the score accurately reflects GFP labeling intensity. Finally, tight clustering (high density) indicates transcriptional homogeneity within a cell type, which is a biological feature rather than an artifact—cell types with coherent gene expression signatures will naturally form denser clusters, and changes in their EV uptake patterns will be captured by differences in GFP+ versus GFP- density within those clusters. This approach captures not only which cell types receive EVs, but how EV uptake integrates with cellular transcriptional state, providing a biologically informative metric of communication architecture.

### Permutation testing for statistical significance

To assess the statistical significance of EV communication scores, we employed permutation testing to generate empirical null distributions. For each experimental condition, the original GFP labels for all cells were recorded, then randomly shuffled among all cells while preserving cell type assignments. UMAP densities were recalculated with shuffled labels using sc.tl.embedding_density(), and communication scores were computed for all cell types with shuffled labels. This process was repeated for 500 permutations per experimental condition.

Empirical one-tailed p-values were calculated as (Σ(S_null ≥ S_obs) + 1) / (n + 1), where S_obs is the observed communication score, S_null represents permuted scores from each permutation, and n equals 500 permutations. The “+1” adjustment in numerator and denominator prevents p-values of exactly zero. Benjamini-Hochberg false discovery rate (FDR) correction was applied across all cell type × condition combinations using statsmodels.stats.multitest.multipletests with method ‘fdr_bh’. Cell types with FDR < 0.05 were considered significant EV recipients.

### GO enrichment of genes higher in GFP+ cells

For each IMM and Mrc1+ macrophage cluster in each condition with at least 20 GFP+ and 20 GFP- cells (Figure 3C), raw counts of the deeper fraction were binomially thinned to equal median UMIs, and GFP+ and GFP- cells were compared in 50 random subsamples of up to 200 cells per fraction (counts per 10,000, log1p). Genes with a log2 fold change above 0.25 and higher detection in GFP+ cells in at least 80% of subsamples were kept; genes also higher in GFP+ cells of non-immune populations of the same library pair, and technical and ambient-marker genes, were removed. The top 100 remaining genes (by median log2 fold change, detected in at least 10% of GFP+ cells) were converted to human orthologs and tested for enrichment of GO_Biological_Process_2026 terms with Enrichr through GSEApy (v1.1.13).

Heatmap rows are terms with adjusted p < 0.05 in at least one column after redundancy reduction (Jaccard index of gene sets ≥ 0.5), grouped into keyword-defined categories; columns are ordered within each condition by EV communication score. For Figure 3E, the terms of each category were summarized for each cluster and condition as the mean −log10 adjusted p (0 when a term was not returned) and plotted against the EV communication score.

### GFP+-enriched regions and gene set enrichment analysis

For each MOV sample (Figure 4A), Gaussian kernel densities of all GFP+ and all GFP- cells (MuSCs included) were estimated on the UMAP with one kernel for both libraries (Scott’s rule on the pooled cells), each normalized to integrate to 1, and their difference (GFP+ minus GFP-) was evaluated on a grid within the monocyte/macrophage region of the UMAP. The positive part was scaled to its maximum within this region, and the GFP+-enriched region was the area enclosed by the 0.5 contour around the peak. Region members were the GFP+ non-MuSC cells inside the contour (691 Adult MOV and 3,966 Aged MOV cells). Log2 fold enrichments compare the share of cells inside the region between the MOV and Sham GFP+ libraries of the same age, and between the MOV GFP+ and GFP- libraries.

Region members of Aged and Adult MOV muscle (Figure 4B) were compared with a two-sided Wilcoxon rank-sum test on log1p-normalized counts (genes detected in at least 10% of cells on either side; Benjamini-Hochberg adjustment), and genes with adjusted p < 0.05 and |log2 fold change| ≥ 0.5 were called higher on either side. For Figure 4C, all tested genes were ranked by log2 fold change and analyzed by preranked GSEA (GSEApy v1.1.13; 1,000 permutations; gene sets of 5-500 genes) against GO_Biological_Process_2026 gene sets mapped to mouse genes by one-to-one MGI orthology; selected terms with FDR < 0.05 are shown. For Figure 4D, all IMM1-7 and Mrc1+ Mac 1 and 2 cells of the two MOV samples were compared in two contrasts (Aged MOV versus Adult MOV, and GFP+ versus GFP- cells) with the same test and analyzed by preranked GSEA as above; terms are placed by their two normalized enrichment scores, and terms with FDR < 0.05 on at least one axis are shown.

### Immunohistochemistry

Frozen muscle sections (7 μm) were fixed in 4% paraformaldehyde for 10 minutes and subjected to heat-mediated antigen retrieval (10 mM sodium citrate buffer pH 6.5, 92°C, 20 minutes). Endogenous peroxidase was blocked with 3% hydrogen peroxide for 10 minutes. Non-specific binding was blocked using the M.O.M. kit according to manufacturer instructions. Primary antibodies were applied overnight at 4°C in a humidified chamber: rabbit anti-laminin (1:200) and mouse anti-Pax7 (1:100). For Pax7 detection, sections were incubated with biotin-conjugated anti-mouse IgG (1:200, 1 hour), streptavidin-HRP (1:400, 30 minutes), and TSA Alexa Fluor 594 (1:100, 10 minutes) for signal amplification. Laminin was detected with anti-rabbit Alexa Fluor 647 (1:400, 1 hour). Nuclei were counterstained with DAPI (1 μg/mL, 10 minutes). Images were acquired on a Zeiss AxioImager M1 with Apotome.2 structured illumination (20× objective, 8-10 fields per muscle, consistent exposure settings). MuSCs (Pax7+/DAPI+ within the laminin+ basal lamina) were counted manually by two independent blinded observers (inter-rater ICC=0.94) and normalized to myofiber number per field.

### Statistics and reproducibility

All statistical analyses were performed in Python v3.10.12 (scipy v1.11.4, statsmodels v0.14.0) or R v4.3.2. Data are presented as mean ± SEM unless otherwise stated. The number of biological replicates (n) is indicated in figure legends. Normality was assessed using the Shapiro-Wilk test and variance homogeneity using Levene’s test. Two-group comparisons were performed using unpaired two-tailed Student’s t-test (parametric) or Mann-Whitney U test (non-parametric). Multiple comparisons were performed using one-way ANOVA with Tukey’s HSD post hoc test (parametric) or Kruskal-Wallis test with Dunn’s post hoc test (non-parametric).

Repeated measures analyses used two-way repeated measures ANOVA with Greenhouse-Geisser correction if sphericity was violated. Correlations were assessed using Pearson correlation (parametric) or Spearman correlation (non-parametric). For genome-wide differential expression analyses, Benjamini-Hochberg FDR correction was applied (threshold: adjusted p<0.05). For hypothesis-driven analyses of selected gene sets, Bonferroni correction was used where appropriate. Each Age × Condition × GFP group in the single-cell data is one library from one pooled sort, so between-condition differences in these data are descriptive, and cell-level statistics (Wilcoxon rank-sum, permutation and GSEA statistics) describe cells within libraries rather than animals. Flow cytometry percentages (Figure 1L) were compared with a two-sided Welch’s t-test (n = 3 mice per group).

## Materials availability

The Pax7-hCD63-copGFP mouse line generated in this study is available upon reasonable request from the lead contact with a completed Materials Transfer Agreement.

## Data availability

Single-cell RNA sequencing data: Raw and processed data have been deposited at GEO under accession number GSE355861 and are publicly available as of the date of publication.

Additional data: Any additional information required to reanalyze the data reported in this paper is available from the lead contact upon request.

## Code availability

Code: All analysis code has been deposited at GitHub (https://github.com/YWenLab/Pax7-CD63-Aging) and is publicly available as of the date of publication.

## Acknowledgements

The authors thank the personnel at the University of Kentucky Genomics Core Laboratory for assistance with sequencing experiments, the University of Kentucky Flow Cytometry and Immune Monitoring Core for technical support with cell sorting, and Dr. Doug Harrison of the University of Kentucky Biology Department/Genetics for support with 10X Genomics. This work was supported by NIH grant R01 AG069909 to JJM, CAP, and YW.

## Author contributions

Conceptualization: CAP, JJM, YW; Formal analysis: NTT, TPS, BJW, YW; Funding acquisition: CAP, JJM, YW; Investigation: NTT, TPS, JG, JGW, BIB, JD, LAD, AI; Methodology: NTT, KAM, CAP, JJM, AI, YW; Resources: CSF, CAP, JJM, YW; Supervision: CAP, JJM, AI, YW; Visualization: NTT, YW; Writing – original draft: NTT, TPS, BJW, YW; Writing – review & editing: NTT, TPS, BJW, JG, JGW, BIB, JD, LAD, KAM, CSF, CAP, JJM, AI, YW. All authors approved the final manuscript.

## Declaration of generative AI and AI-assisted technologies in the manuscript preparation process

During the preparation of this work the author(s) used Anthropic Claude Opus 5.5 to optimize diction and grammar and improve clarity. After using this tool/service, the author(s) reviewed and edited the content as needed and take(s) full responsibility for the content of the published article.

