## Supplementary figures and images for "Mapping Stem Cell Extracellular Vesicle Recipients Reveals Age-Dependent Retargeting"

### Supplemental Figures S1-S5

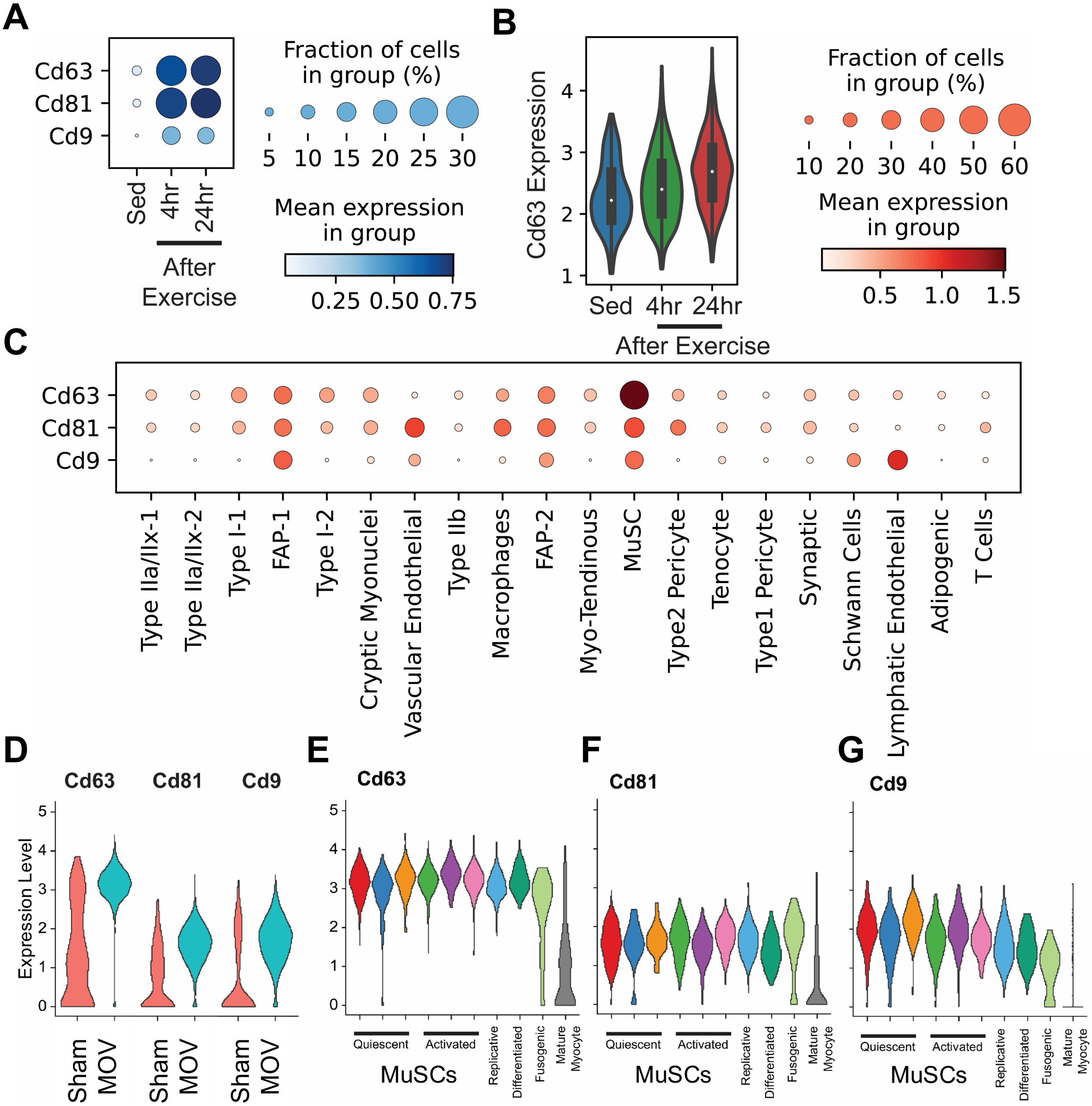

A
Cd63
Cd81
Cd9
Sed
4hr
24hr
After Exercise
Fraction of cells in group (%)
5 10 15 20 25 30
Mean expression in group
0.25 0.50 0.75
B
Cd63 Expression
4
3
2
1
Sed
4hr
24hr
After Exercise
Fraction of cells in group (%)
10 20 30 40 50 60
Mean expression in group
0.5 1.0 1.5
C
Cd63
Cd81
Cd9
Type IIa/IIx-1
Type IIa/IIx-2
Type I-1
FAP-1
Type I-2
Cryptic Myonuclei
Vascular Endothelial
Type IIb
Macrophages
FAP-2
Myo-Tendinous
MuSC
Type2 Pericyte
Tenocyte
Type1 Pericyte
Synaptic
Schwann Cells
Lymphatic Endothelial
Adipogenic
T Cells
D
Cd63 Cd81 Cd9
Expression Level
5
4
3
2
1
0
Sham
MOV
Sham
MOV
Sham
MOV
E
Cd63
5
4
3
2
1
0
Quiescent
Activated
MuSCs
Replicative
Differentiated
Fusogenic
Mature Myocyte
F
Cd81
Quiescent
Activated
MuSCs
Replicative
Differentiated
Fusogenic
Mature Myocyte
G
Cd9
Quiescent
Activated
MuSCs
Replicative
Differentiated
Fusogenic
Mature Myocyte


**Figure S1**

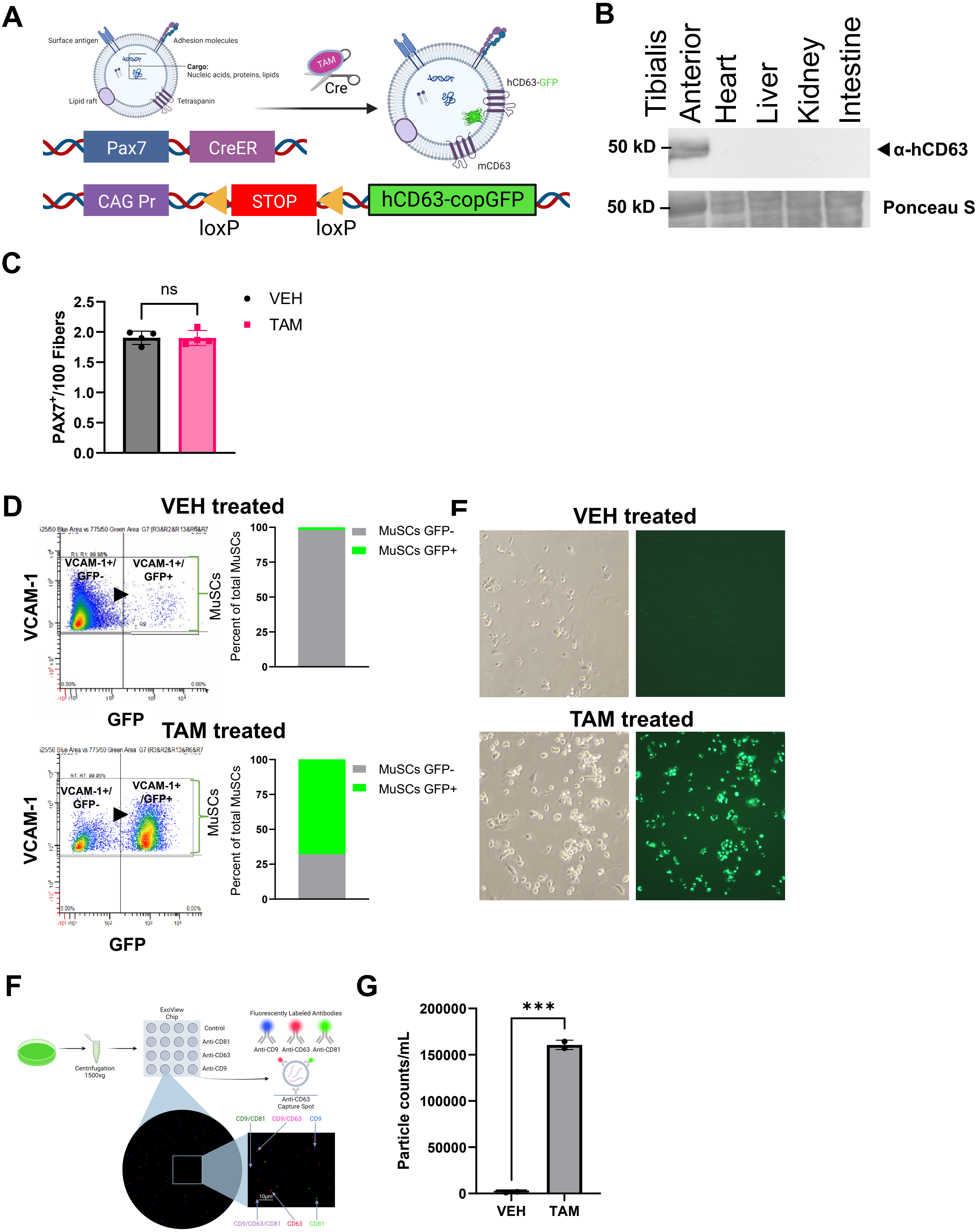

A
Surface antigen
Adhesion molecules
Cargo:
Nucleic acids, proteins, lipids
Lipid raft
Tetraspanin
TAM
Cre
hCD63-GFP
mCD63
Pax7
CreER
CAG Pr
loxP
STOP
loxP
hCD63-copGFP
B
Tibialis Anterior
Heart
Liver
Kidney
Intestine
50 kD
α-hCD63
50 kD
Ponceau S
C
ns
VEH
TAM
PAX7$^+$/100 Fibers
2.5
2.0
1.5
1.0
0.5
0.0
D
VEH treated
525/50 Blue Area vs 775/50 Green Area G7 (R3&R2&R13&R6&R7
R1: R1: 99.98%
VCAM-1+/ GFP-
VCAM-1+/ GFP+
R9
MuSCs
VCAM-1
$10^4$
$10^3$
$10^2$
$10^1$
$-10^1$
0.00%
0.00%
$-10^1$
$10^1$
$10^2$
$10^3$
$10^4$
GFP
Percent of total MuSCs
100
75
50
25
0
MuSCs GFP-
MuSCs GFP+
TAM treated
525/50 Blue Area vs 775/50 Green Area G7 (R3&R2&R13&R6&R7
R1: R1: 99.95%
VCAM-1+/ GFP-
VCAM-1+ /GFP+
R9
MuSCs
VCAM-1
$10^4$
$10^3$
$10^2$
$10^1$
$-10^1$
0.00%
0.00%
$-10^1$
$10^1$
$10^2$
$10^3$
$10^4$
GFP
Percent of total MuSCs
100
75
50
25
0
MuSCs GFP-
MuSCs GFP+
E
VEH treated
TAM treated
F
Centrifugation 1500xg
ExoView Chip
Control
Anti-CD81
Anti-CD63
Anti-CD9
Fluorescently Labeled Antibodies
Anti-CD9
Anti-CD63
Anti-CD81
Anti-CD63 Capture Spot
CD9/CD81
CD9/CD63
CD9
10μm
CD9/CD63/CD81
CD63
CD81
G
***
Particle counts/mL
200000
150000
100000
50000
0
VEH
TAM


**Figure S2**

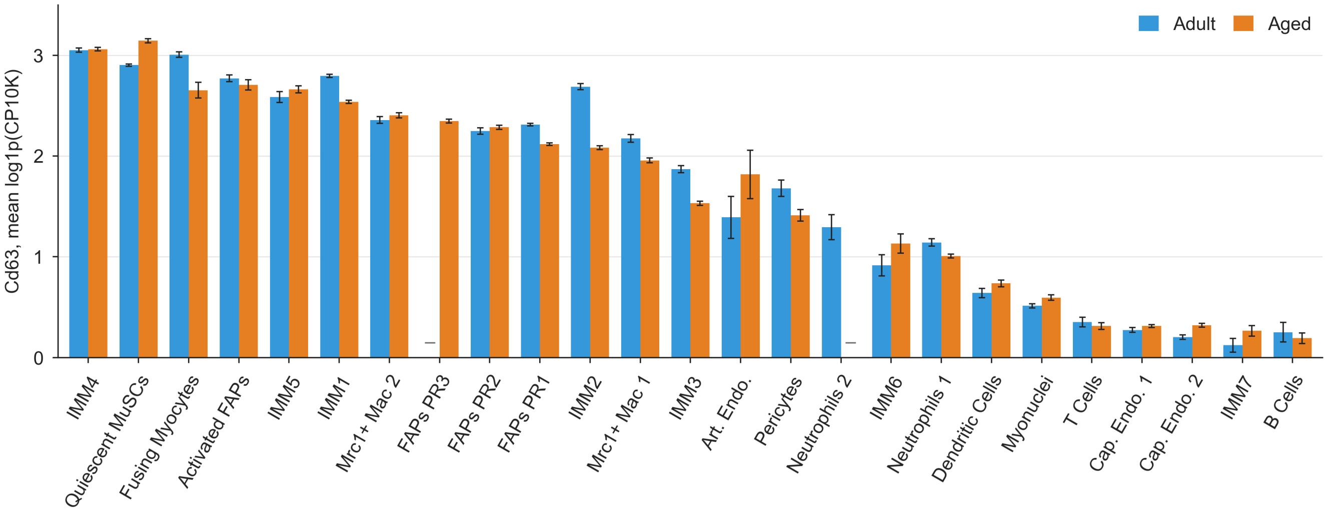

Adult
Aged
Cd63, mean log1p(CP10K)
3
2
1
0
IMM4
Quiescent MuSCs
Fusing Myocytes
Activated FAPs
IMM5
IMM1
Mrc1+ Mac 2
FAPs PR3
FAPs PR2
FAPs PR1
IMM2
Mrc1+ Mac 1
IMM3
Art. Endo.
Pericytes
Neutrophils 2
IMM6
Neutrophils 1
Dendritic Cells
Myonuclei
T Cells
Cap. Endo. 1
Cap. Endo. 2
IMM7
B Cells


**Figure S3**

**A**

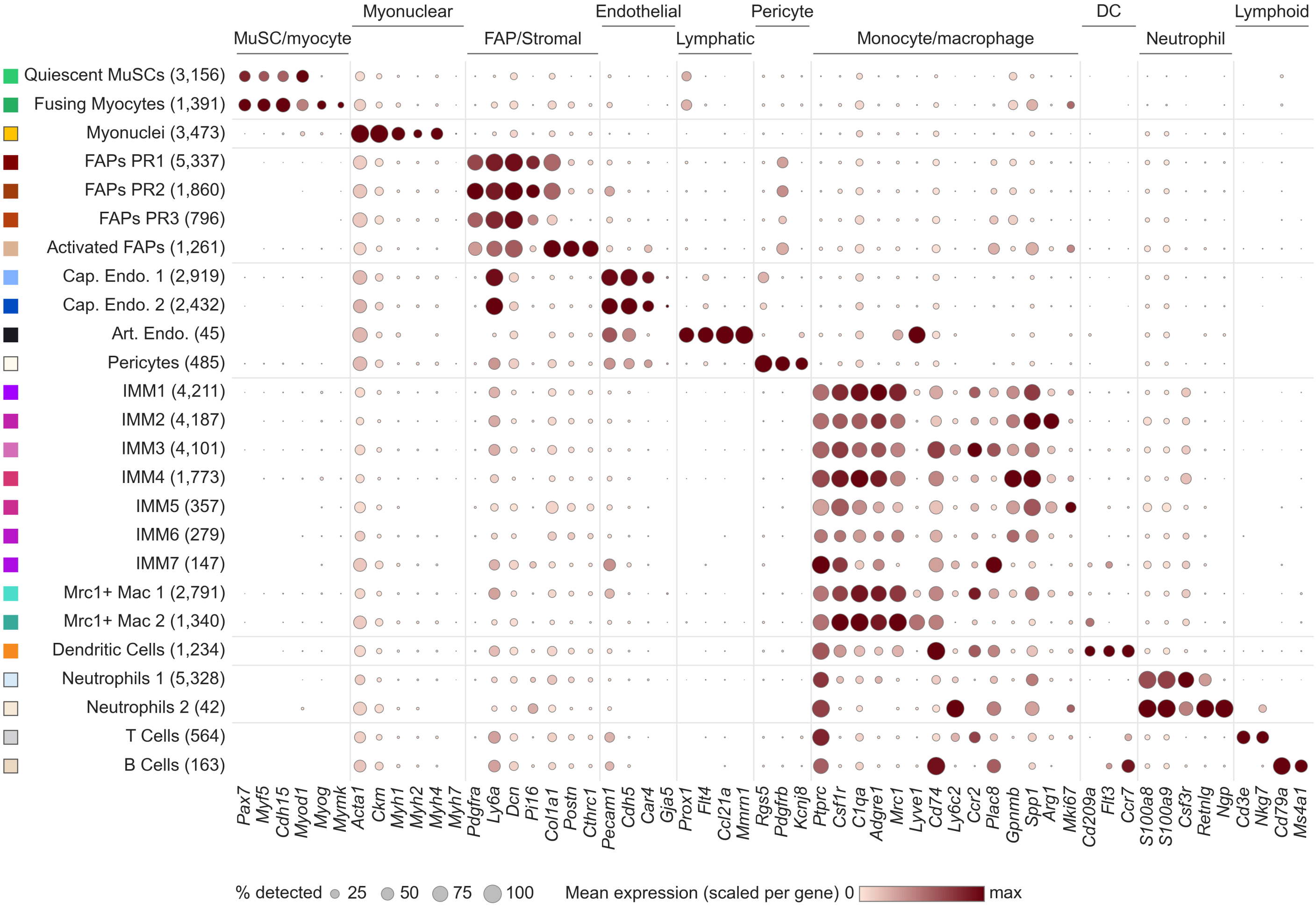

MuSC/myocyte
Myonuclear
FAP/Stromal
Endothelial
Lymphatic
Pericyte
Monocyte/macrophage
DC
Neutrophil
Lymphoid
Quiescent MuSCs (3,156)
Fusing Myocytes (1,391)
Myonuclei (3,473)
FAPs PR1 (5,337)
FAPs PR2 (1,860)
FAPs PR3 (796)
Activated FAPs (1,261)
Cap. Endo. 1 (2,919)
Cap. Endo. 2 (2,432)
Art. Endo. (45)
Pericytes (485)
IMM1 (4,211)
IMM2 (4,187)
IMM3 (4,101)
IMM4 (1,773)
IMM5 (357)
IMM6 (279)
IMM7 (147)
Mrc1+ Mac 1 (2,791)
Mrc1+ Mac 2 (1,340)
Dendritic Cells (1,234)
Neutrophils 1 (5,328)
Neutrophils 2 (42)
T Cells (564)
B Cells (163)
Pax7 Myf5 Cdh15 Myod1 Myog Mymk
Acta1 Ckm Myh1 Myh2 Myh4 Myh7
Pdgfra Ly6a Dcn Pi16 Col1a1 Postn Cthrc1
Pecam1 Cdh5 Car4 Gja5
Prox1 Flt4 Ccl21a Mmrn1
Rgs5 Pdgfrb Kcnj8
Ptprc Csf1r C1qa Adgre1 Mrc1 Lyve1 Cd74 Ly6c2 Ccr2 Plac8 Gpnmb Spp1 Arg1 Mki67
Cd209a Flt3 Ccr7
S100a8 S100a9 Csf3r Retnlg Ngp
Cd3e Nkg7 Cd79a Ms4a1
% detected 25 50 75 100
Mean expression (scaled per gene) 0 max


**B**

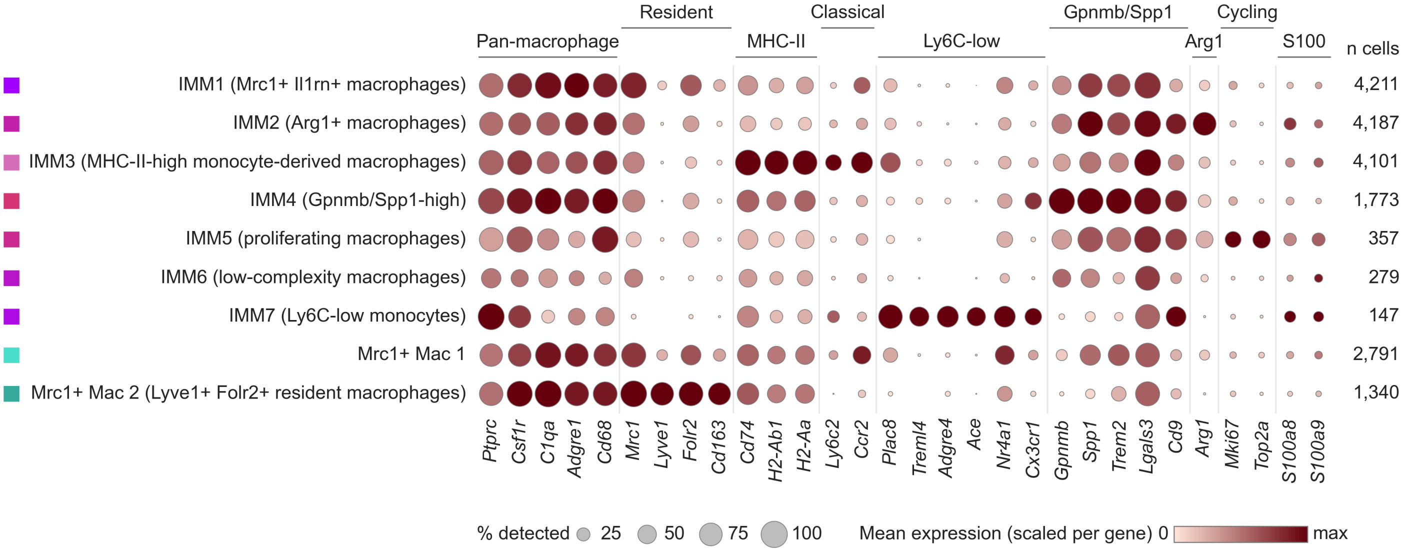

Pan-macrophage
Resident
MHC-II
Classical
Ly6C-low
Gpnmb/Spp1
Arg1
Cycling
S100
n cells
IMM1 (Mrc1+ Il1rn+ macrophages) 4,211
IMM2 (Arg1+ macrophages) 4,187
IMM3 (MHC-II-high monocyte-derived macrophages) 4,101
IMM4 (Gpnmb/Spp1-high) 1,773
IMM5 (proliferating macrophages) 357
IMM6 (low-complexity macrophages) 279
IMM7 (Ly6C-low monocytes) 147
Mrc1+ Mac 1 2,791
Mrc1+ Mac 2 (Lyve1+ Folr2+ resident macrophages) 1,340
Ptprc Csf1r C1qa Adgre1 Cd68
Mrc1 Lyve1 Folr2 Cd163
Cd74 H2-Ab1 H2-Aa
Ly6c2 Ccr2
Plac8 Treml4 Adgre4 Ace Nr4a1 Cx3cr1
Gpnmb Spp1 Trem2 Lgals3 Cd9
Arg1
Mki67 Top2a
S100a8 S100a9
% detected 25 50 75 100
Mean expression (scaled per gene) 0 max


**Figure S4**

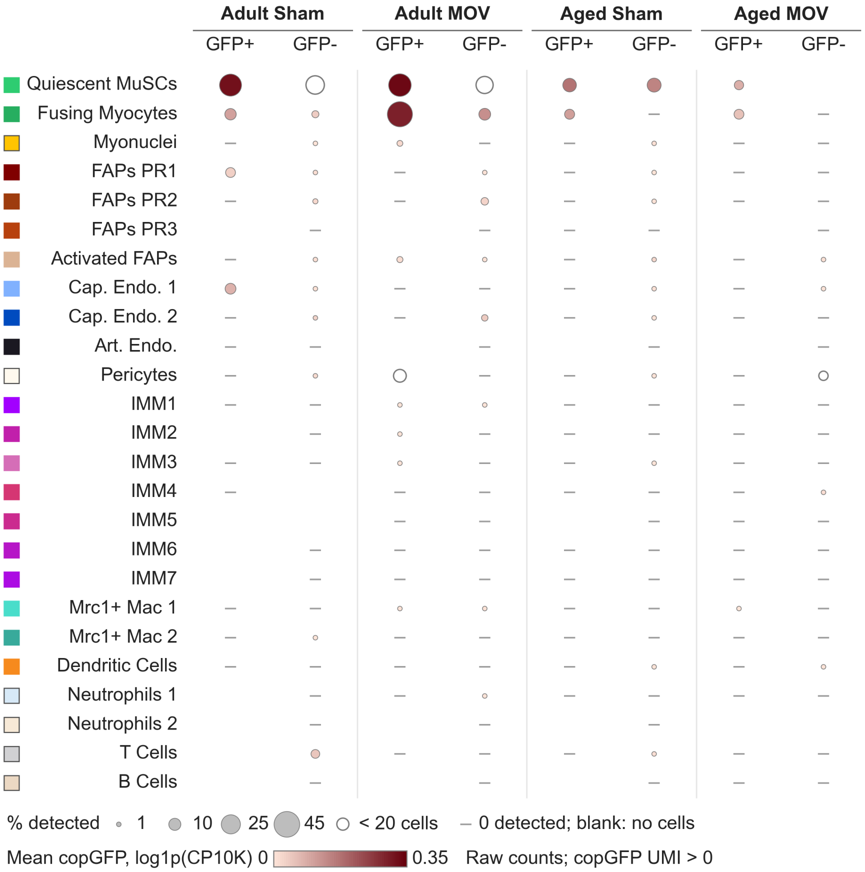

Adult Sham
Adult MOV
Aged Sham
Aged MOV
GFP+
GFP-
GFP+
GFP-
GFP+
GFP-
GFP+
GFP-
Quiescent MuSCs
Fusing Myocytes
Myonuclei
FAPs PR1
FAPs PR2
FAPs PR3
Activated FAPs
Cap. Endo. 1
Cap. Endo. 2
Art. Endo.
Pericytes
IMM1
IMM2
IMM3
IMM4
IMM5
IMM6
IMM7
Mrc1+ Mac 1
Mrc1+ Mac 2
Dendritic Cells
Neutrophils 1
Neutrophils 2
T Cells
B Cells
% detected 1 10 25 45
< 20 cells
— 0 detected; blank: no cells
Mean copGFP, log1p(CP10K) 0 0.35
Raw counts; copGFP UMI > 0


**Figure S5**
