## Supplementary Figure Legends S1-S5 for "Mapping Stem Cell Extracellular Vesicle Recipients Reveals Age-Dependent Retargeting"

### *Figure S1: Tetraspanin expression in muscle stem cells (MuSCs) in published exercise datasets.*

Reanalysis of published single-nucleus RNA-seq data after weighted wheel running (A-C; GEO: GSE162307) and single-cell RNA-seq data after mechanical overload (D-G; GEO: GSE235102), both from adult mice. These are external datasets, not the mice of this study; cell type labels are those of the reference datasets, and transcript abundance does not measure EV secretion. A. Expression of the tetraspanin genes *Cd63*, *Cd81* and *Cd9* in skeletal muscle at sedentary baseline and 4 h and 24 h after weighted wheel running. Dot size, fraction of nuclei expressing each gene; color, mean expression. B. *Cd63* expression in all skeletal muscle nuclei at the same time points. C. Cell type-specific expression of the three tetraspanins: MuSCs express *Cd63* at the highest level among the muscle-resident populations of that dataset. Dot size and color as in A. D. In mechanical overload (MOV), *Cd63* is the most responsive of the three tetraspanins in MuSCs. E. *Cd63* across MuSC quiescence, activation, replication and differentiation; expression falls as fusion begins (lime green) and is lowest in the myonuclei of that dataset (gray). F. *Cd81* and G. *Cd9* are expressed at lower levels in MuSCs than *Cd63*.

### *Figure S2: MuSC-specific CD63-copGFP reporter and validation of EV labeling.*

A. Schematic of the Pax7-CreERT2; Rosa26-hCD63-copGFP reporter. After tamoxifen-induced Cre recombination in Pax7+ MuSCs, human CD63 fused to copGFP is expressed and incorporated into multivesicular bodies and intraluminal vesicles, which are released as EVs, so that MuSC-derived EVs and the cells that acquire them carry the label. B. Western blot with an anti-human CD63 antibody of tissue lysates from a tamoxifen-treated reporter mouse. The ~50 kDa hCD63-copGFP band is detected in tibialis anterior but not in heart, liver, kidney or intestine. Ponceau S staining of the same membrane is shown as a loading reference; its intensity is not uniform across lanes. No vehicle-treated or wild-type lysate was included, so the blot does not test tamoxifen dependence or whether MuSC-derived label reaches cells outside muscle. C. Pax7+ MuSCs per 100 myofibers in vehicle- and tamoxifen-treated mice (mean ± SEM; VEH $1.90 \pm 0.05$, TAM $1.90 \pm 0.06$, as plotted; ns, unpaired two-tailed t-test). Points, individual values. D. Flow cytometry of VCAM-1+ MuSCs from vehicle- (top) and tamoxifen-treated (bottom) mice, with the percentage of GFP- (gray) and GFP+ (green) MuSCs: approximately 70% of VCAM-1+ MuSCs were GFP+ after tamoxifen and 2.1% after vehicle (one bar per group as plotted). E. Representative brightfield (left) and fluorescence (right) images of FACS-isolated MuSCs from vehicle- (top) and tamoxifen-treated (bottom) mice after 3 days in culture. CD63-copGFP fluorescence is visible in MuSCs from tamoxifen-treated mice; individual vesicles are not resolved. F. ExoView single-particle imaging of conditioned media from FACS-isolated MuSCs cultured for 3 days: workflow (left) and representative capture-spot images (right) showing that secreted hCD63+ vesicles also carry the canonical EV markers CD81 and CD9. G. Particle counts per millilitre of conditioned media from vehicle- and tamoxifen-treated MuSCs (mean ± SEM; VEH $486 \pm 78$, TAM $157,432 \pm 8,921$ particles/mL; $p < 0.001$, unpaired two-tailed t-test; $n = 3$ per group).

### *Figure S3: Endogenous Cd63 expression by cell type in adult and aged muscle.*

Mean endogenous *Cd63* expression per cell, log1p of counts per 10,000 UMIs, in each of the 25 annotated cell types of this study's 49,672 cells, in adult (blue) and aged (orange) muscle. Bars, mean; whiskers, SEM across cells; all eight libraries (Sham and MOV, GFP+ and GFP- sorts) are pooled within each age, and cell types are ordered by the mean of all cells. A cell type and age with fewer than 20 cells is not drawn (dash: FAPs PR3 in adult, 4 cells; neutrophils 2 in aged, 2 cells). Quiescent MuSCs, fusing myocytes, IMM4 and activated FAPs are the highest-expressing populations. Each age and condition is one GFP+ and one GFP- library, so these values are descriptive; adult and aged samples were sorted with different gate templates.

*Figure S4: Cluster key: canonical markers and monocyte/macrophage identities.*

A. Canonical marker genes (columns, grouped by lineage) in the 25 clusters (rows; cluster names as in Figure 2A, with IMM1-IMM7 and Mrc1+ Mac 1 and 2; cells per cluster in parentheses). Dot size, percentage of cells with the gene detected; color, mean log1p-normalized expression of raw counts, scaled per gene to the panel maximum. B. Markers of the nine monocyte and macrophage clusters, with each cluster's marker-based identity in parentheses; the Mrc1+ Mac 1 row carries no identity because its identity repeats the cluster name. Dot size and color as in A.

*Figure S5: copGFP transgene transcript by cell type and library.*

copGFP transcript detection in each cell type and library (columns: Adult Sham, Adult MOV, Aged Sham and Aged MOV, each with its GFP+ and GFP- library). Dot area, percentage of cells with copGFP detected (copGFP UMI > 0, raw counts); color, mean copGFP log1p-normalized expression; open circles, fewer than 20 cells in that stratum; gray dash, no copGFP detected; blank, no cells. Detection is largely restricted to quiescent MuSCs and fusing myocytes, the transgene-expressing populations, and is rare in the GFP+ cells of other types. Low detection of a transgene transcript does not prove its absence. One GFP+ and one GFP- library per condition; descriptive.

**Supplementary Table 1 | Key resources**

| REAGENT or RESOURCE | SOURCE | IDENTIFIER |
| --- | --- | --- |
| **Antibodies** | | |
| Anti-VCAM-1 (CD106)-APC | BioLegend | Cat#105718; RRID:AB_493507 |
| Anti-CD31 (PECAM-1)-PE | BioLegend | Cat#102408; RRID:AB_312913 |
| Anti-CD45 (PTPRC)-PE | BioLegend | Cat#103106; RRID:AB_312971 |
| Anti-Sca-1 (Ly6A/E)-PE | BioLegend | Cat#108108; RRID:AB_313343 |
| Anti-CD16/CD32 (Fc Block) | BD Biosciences | Cat#553142; RRID:AB_394656 |
| Rabbit anti-Laminin | Sigma-Aldrich | Cat#L9393; RRID:AB_477163 |
| Mouse anti-Pax7 | DSHB | Cat#PAX7; RRID:AB_528428 |
| Goat anti-Rabbit IgG Alexa Fluor 647 | Invitrogen | Cat#A-21245; RRID:AB_2535813 |
| Biotin-conjugated anti-Mouse IgG | Vector Labs | Cat#BA-9200; RRID:AB_2336171 |
| Streptavidin-HRP | Vector Labs | Cat#SA-5004; RRID:AB_2336529 |
| Anti-CD9-CF488 (ExoView) | NanoView Biosciences | Cat#EXOR-EAB-M-CD9-CF488A |
| Anti-hCD63-CF647 (ExoView) | NanoView Biosciences | Cat#EXOR-EAB-H-CD63-CF647A |
| Anti-CD81-CF555 (ExoView) | NanoView Biosciences | Cat#EXOR-EAB-M-CD81-CF555A |
| **Chemicals, peptides, and recombinant proteins** | | |
| Tamoxifen | Sigma-Aldrich | Cat#T5648 |
| Sunflower seed oil | Sigma-Aldrich | Cat#S5007 |
| Collagenase Type II | Worthington Biochemical | Cat#LS004177 |
| Recombinant human basic FGF | PeproTech | Cat#100-18B |
| Exosome-depleted FBS | Thermo Fisher | Cat#A2720803 |
| DAPI | Sigma-Aldrich | Cat#D9542 |
| Buprenorphine | Henry Schein | Cat#1311583 |
| Sodium pentobarbital | Vortech Pharmaceuticals | Cat#ANADA 200-071 |

| | | |
|---|---|---|
| **Critical commercial assays** | | |
| Chromium Single Cell 3' Kit v3.1 | 10x Genomics | Cat#PN-1000269 |
| ExoView Tetraspanin Kit (Mouse) | NanoView Biosciences | Cat#EV-TETRA-M |
| M.O.M. Immunodetection Kit | Vector Labs | Cat#BMK-2202 |
| TSA Plus Fluorescence Kit | Akoya Biosciences | Cat#NEL744001KT |
| **Deposited data** | | |
| Raw scRNA-seq data | This paper; GEO | GEO: GSE355861 |
| Processed scRNA-seq data | This paper; GEO | GEO: GSE355861 |
| Analysis code | This paper; GitHub | https://github.com/YWenLab/Pax7-CD63-Aging |
| **Experimental models: Organisms/strains** | | |
| Mouse: C57BL/6J | The Jackson Laboratory | JAX: 000664; RRID:IMSR_JAX:000664 |
| Mouse: Pax7^CreERT2/CreERT2^ | The Jackson Laboratory | JAX: 017763; RRID:IMSR_JAX:017763 |
| Mouse: Rosa26^hCD63-copGFP^ | The Jackson Laboratory | JAX: 039508; RRID:IMSR_JAX:039508 |
| **Software and algorithms** | | |
| Cell Ranger | 10x Genomics | v9.0.0; https://support.10xgenomics.com |
| Python | Python Software Foundation | v3.10.12; https://www.python.org |
| Scanpy | Wolf et al., 2018 | v1.9.6; https://scanpy.readthedocs.io |
| scVI-tools | Lopez et al., 2018 | v1.4.0.post1; https://scvi-tools.org |
| SOLO | Bernstein et al., 2020 | v1.3; https://docs.scvi-tools.org |
| pyDESeq2 | This paper | v0.4.2; https://pydeseq2.readthedocs.io |
| R | R Core Team, 2023 | v4.3.2; https://www.r-project.org |
| Seurat | Hao et al., 2024 | v5.0.1; https://satijalab.org/seurat |

| | | |
|---|---|---|
| GSEApy | Fang et al., 2023 | v1.1.13; https://gseapy.readthedocs.io |
| FlowKit | White et al., 2021 | v1.3.2; https://github.com/whitews/FlowKit |
| GraphPad Prism | GraphPad Software | v10.0; https://www.graphpad.com |
| **Other** | | |
| Cytek Aurora spectral flow cytometer | Cytek Biosciences | N/A |
| ExoView R100 | NanoView Biosciences | N/A |
| NovaSeq X Plus | Illumina | N/A |
| iCyt Synergy SY3200 Cell Sorter | Sony Biotechnology | N/A |
| Zeiss AxioImager M1 | Carl Zeiss Microscopy | N/A |
